# Phenotypic assessment and spatial mapping of macrophage populations in thyroid cancer identify an association between MARCO expression and outcome

**DOI:** 10.64898/2026.12.17.774864

**Authors:** Megan L. Tigue, Channing Chi, HuaChang Chen, Matthew A. Loberg, Sheau-Chiann Chen, Chia-Chin Wu, George J. Xu, Claudia C. Wahoski, Kailey P. Caroland, Sophia M. Shaddy, James L. Netterville, Sarah L. Rohde, Carmen C. Solórzano, Lindsay A. Bischoff, Naira Baregamian, Ryan H. Belcher, Barbara A. Murphy, Jennifer H. Choe, Jennifer R. Wang, Eric C. Huang, Luciane T. Kagohara, Ethan Lee, Quanhu Sheng, Vivian L. Weiss

## Abstract

Tumor-associated macrophages (TAMs) are plastic immune cells that adopt diverse, tissue-specific states and shape the tumor microenvironment. The role of TAMs in thyroid cancer has been understudied despite the high incidence of this cancer. To better understand TAM biology across the spectrum of indolent papillary thyroid carcinoma (PTC) to lethal anaplastic thyroid carcinoma (ATC), we used an integrated single-cell RNA sequencing atlas to define four distinct TAM populations: FOLR2+, SPP1+MARCO+, CXCL10+, and IL1B+. We then used multiplex immunofluorescence and 10x Visium spatial transcriptomics to map their localization and predicted signaling. Finally, we assessed their association with clinical outcomes across three separate bulk sequencing cohorts. We found that all four macrophage populations were present in PTC and ATC, but macrophage composition and interactions shifted with histology. FOLR2+ macrophages showed histology-dependent patterns of cancer-associated fibroblast (CAF) co-localization and predicted signaling. SPP1+MARCO+ macrophages were found at necrotic borders in ATC, and *MARCO* expression was associated with shorter progression-free survival in the mixed-histology VUMC/UW cohort and in two PTC-only cohorts. CXCL10+ macrophages were enriched in lymphocyte-rich tissues and localized with T cells. Finally, IL1B+ macrophages co-localized with inflammatory cancer-associated fibroblasts (iCAFs) and supported an inflammatory niche that was tumor-distant. Overall, we defined and spatially mapped four distinct macrophage populations across well-differentiated and aggressive thyroid cancers and discovered *MARCO* expression was associated with poor outcome. This study provides crucial information about macrophage subtypes and their interactions within the tumor microenvironment, laying a foundation for improved diagnostics, prognostication, and immunotherapy for thyroid cancer.

## Introduction

Macrophages are plastic and heterogeneous innate immune cells that are important for maintaining homeostasis and mitigating infection (1). They also mediate chronic inflammation in diseases like cancer (2,3). Macrophages have historically been classified based on a simplified model of polarization: “M1” macrophages being considered pro-inflammatory/anti-tumorigenic, while “M2” macrophages are classified as anti-inflammatory/pro-tumorigenic. However, the significant plasticity of macrophages and wide spectrum of functional activation states *in vivo* are not fully reflected in this simplified model (4).

Tumor-associated macrophages (TAMs) play several important roles in the tumor microenvironment (TME) with complexity beyond the “M1” and “M2” model. Pro-tumorigenic TAMs directly promote tumor cell proliferation and invasion, angiogenesis, therapy resistance, and immunosuppression (2,3). In contrast, inflammatory-type TAMs produce cytokines that recruit cytotoxic T cells (5). However, increasing evidence suggests that inflammatory TAMs, such as those that produce large amounts of interleukin-1 beta (IL-1β), can also promote tumor formation and progression (6,7). TAM phenotypes are also shaped by neighboring cells, such as cancer-associated fibroblasts (CAFs), which recruit monocytes and promote distinct macrophage states (8). The increased use of single-cell RNA sequencing (scRNA-seq) has allowed the field to gain a better understanding of the diversity of macrophage phenotypes and their association with key functions, such as the promotion of angiogenesis or metastasis. Pan-cancer sequencing studies have demonstrated great phenotypic diversity among macrophages across cancer types. Even similar subsets of TAMs can exhibit distinct functional phenotypes in different diseases (9). This complexity makes thorough assessment of macrophage subsets for a given tumor type both complicated and essential for effective therapeutic intervention.

Despite the increasing incidence of thyroid cancer worldwide, studies of its immune microenvironment are still lacking compared to other cancer types (10). Papillary thyroid carcinoma (PTC) is a well-differentiated form of thyroid cancer that represents the most common histological subtype. It has a high survival rate and effective treatment options (11). Meanwhile, anaplastic thyroid carcinoma (ATC), a type of dedifferentiated thyroid cancer, is highly lethal.

ATC is one of the most aggressive solid tumors, with a median survival of only six months and few effective treatment options available (11). Despite this dismal prognosis, recent clinical trials utilizing immune checkpoint inhibitors in combination with targeted agents have shown promise, extending survival in some ATC patients to a median of 19 months (12). These advances indicate that some anaplastic tumors may respond to immunotherapies. Increasing our understanding of the immunosuppressive landscape of thyroid cancer could help identify which patients may benefit from immunotherapy treatments.

As in other cancer types, greater infiltration of macrophages is associated with more aggressive disease and worse outcomes in thyroid cancer (13). A previous study from our group defined a Molecular Aggression and Prediction (MAP) score based on the expression of key genes in bulk RNA-seq samples and found that “M2-like” TAMs were enriched in aggressive disease and ATC (14). Since TAMs in thyroid cancer had not been previously defined, the study relied on available deconvolution algorithms, which inferred immune cell composition from bulk tumor transcriptomic profiles and classified macrophages into generic, predefined M1 or M2 phenotypes (15). Other studies have elaborated on this finding by using scRNA-seq to define more nuanced TAM populations in thyroid cancer (16–18). However, these studies employed relatively small sample sizes and did not provide a comprehensive analysis of TAM subsets across thyroid cancer differentiation states. A detailed evaluation of the distinct phenotypes, localization, and cellular interactions of TAM populations across thyroid cancer histological subtypes is needed.

Our current study expands upon previous work by defining the phenotypic and spatial diversity of TAM populations in thyroid cancer across differentiated and dedifferentiated tumors. We utilized a thyroid cancer scRNA-seq atlas previously generated by our lab composed of 81 thyroid cancer tissue samples to define four unique TAM subsets: FOLR2+, SPP1+MARCO+, CXCL10+, and IL1B+ (19). Mapping of these genes onto three bulk RNA-sequencing cohorts revealed a potential prognostic role for *MARCO* expression. Additionally, we identified the differential localization of TAM populations within and across thyroid tumors using spatial transcriptomic analysis and multiplex immunofluorescence (IF). Finally, we used scRNA-seq to evaluate the predicted interaction between TAMs and other cells within the tumor microenvironment. As TAMs play an important role in orchestrating an immunosuppressive tumor microenvironment, defining their subtypes, locations, and interactions is crucial for developing novel treatments for aggressive thyroid cancer.

## Results

### Identification of four distinct TAM populations

We defined myeloid subpopulations from our thyroid cancer single-cell atlas by integrating scRNA-seq data from 81 previously profiled thyroid specimens, including 20 normal or tumor-adjacent samples, 39 PTCs, and 22 ATCs (Fig. 1A) (16–19,31–34). Eleven unique myeloid subclusters (48,952 cells) were defined from an initial 54,532 myeloid cells (Fig. 1B). Expression analysis was performed to identify marker genes of each myeloid subcluster, and annotations were based on their differential expression compared to all other myeloid clusters, together with canonical markers (Fig. 1C, Supplemental Table 2). Five distinct macrophage subpopulations and six non-macrophage subpopulations with unique gene signatures were identified (Fig. 1C, Supplemental Figure 1). Dendritic cells (cDC1, cDC2, cDC3) as well as CD14+ and CD16+ monocyte populations were defined based on consensus with previously published markers (9). Proliferating myeloid cells (cluster 6) were primarily defined as a cell state by their high expression of markers of cellular proliferation and cell cycle progression, including *TOP2A, UBE2C*, and *MKI67.* This population was not evaluated further due to its cellular heterogeneity.

**Figure 1:**
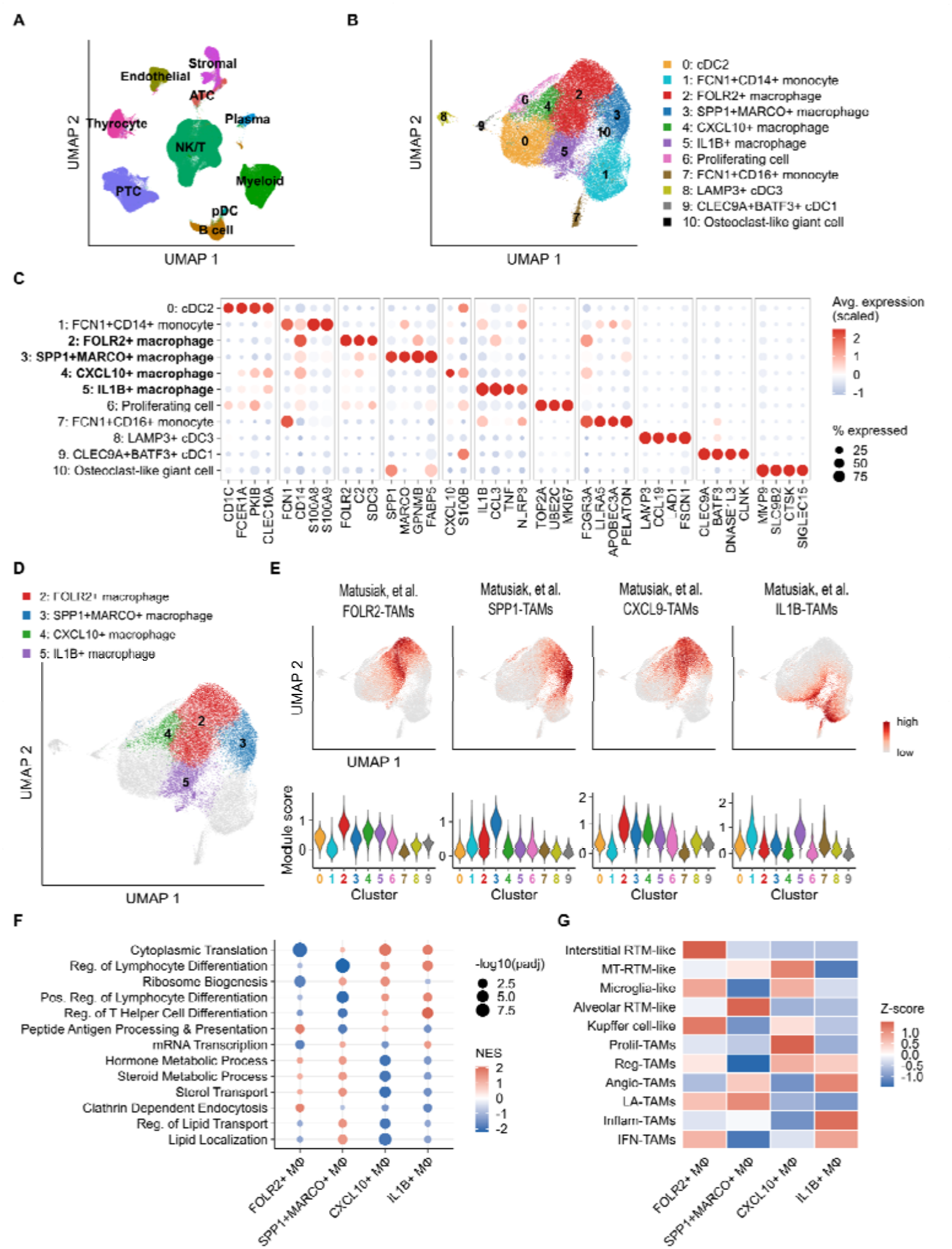
Myeloid subclustering of an integrated single-cell RNA sequencing atlas identifies 4 unique macrophage populations in thyroid cancer. a) Uniform manifold approximation and projection (UMAP) plot depicting the entire previously published single-cell atlas (16–18,31–34) annotated by broad cell type. b) UMAP subclustering of the broad myeloid cluster, colored by unique subclusters. c) Scaled dot plot showing expression of marker genes associated with each subpopulation identified (dot size indicates fraction of cells expressing each gene, color indicates scaled mean expression). Marker genes were identified with Seurat’s FindAllMarkers function, comparing each subpopulation with all other myeloid cells (Supplemental Table 2); representative and canonical marker genes are shown. d) UMAP highlighting the four primary macrophage populations identified. e) UMAP of myeloid population showing module scores for FOLR2+, SPP1+, CXCL9+, and IL1B+ TAM populations from Matusiak, et al. (22) with violin plots below depicting Signature module scores by myeloid subcluster. f) Dot plot of selected Gene Ontology (GO) Biological Processes enriched in each of the four macrophage subpopulations relative to the other three. Enrichment was performed using GSEA on all genes ranked by differential expression (dot size = −log_10_ (padj) and color = NES). The top five terms per subpopulation were generated using the selected terms shown. g) Heat map of mean signature z-scores for published tumor-associated macrophage programs (Ma et al. (23)) across the macrophage subpopulations.

The remaining five clusters represent distinct macrophage populations. Broad expression of key macrophage marker genes, including *C1QA-C*, *CD68*, and *CD163*, was confirmed in these populations (Supplemental Figure 2A). Cluster 2 (FOLR2+ macrophages) was defined by high expression of folate receptor-beta (*FOLR2*), which is often considered a marker of tissue-resident macrophage populations in breast and colon tissues and is associated with both pro- and anti-tumorigenic macrophages in other cancers (22,35). Cluster 3 (SPP1+MARCO+ macrophages) was marked by high expression of *MARCO* and *SPP1*. SPP1+ and MARCO+ macrophages have been characterized as tumor-promoting and/or immunosuppressive in other cancer contexts (36,37). Cluster 4 (CXCL10+ macrophages) was primarily identified by high expression of *C1QA, C1QB,* and *C1QC* and moderate but relatively higher expression of other genes, including *CXCL10* and *S100B*. Cluster 5 (IL1B+ macrophages) was marked by expression of inflammatory genes, such as *IL1B, TNF,* and *CCL3* (16,38). Cluster 10 had differential expression of genes that are highly expressed by osteoclasts and other types of multinucleated giant cells (MGCs), including *MMP9*, *SLC9B2*, and *CTSK* (39). MGCs have been described in thyroid cancer, and high numbers of MGCs in PTC are associated with more aggressive disease (40). However, because the 113 cells representing this cluster were derived from a single patient sample of ATC from Luo, et al., generalizability of this population to other thyroid tumors is limited (Supplemental Figure 2B) (31). Therefore, we excluded cluster 10 from downstream analysis. Four macrophage populations (clusters 2, 3, 4, and 5) were carried forward for phenotypic and spatial assessment (Fig. 1D).

Direct comparison of our TAM populations with those from another tumor study in colorectal cancer (22) showed partial overlap (Fig. 1E; Supplemental Figure 2C). Furthermore, gene ontology results showed population-specific enrichment patterns (Fig. 1F). FOLR2+ macrophages were enriched for peptide antigen processing and clathrin-dependent endocytosis in addition to hormone and steroid metabolic processes and sterol transport. SPP1+MARCO+ macrophages were enriched for sterol transport, hormone metabolic processes, regulation of lipid transport, and cytoplasmic translation. Meanwhile, CXCL10+ and IL1B+ macrophages were enriched for regulation of lymphocyte differentiation and cytoplasmic translation, with CXCL10+ macrophages also enriched for ribosome biogenesis. Finally, our macrophage populations were scored using consensus gene signatures proposed by Ma, et al. (2022) to represent the spectrum of macrophage phenotypes across cancer types (23). While some myeloid clusters had high concordance with one of these proposed gene signatures, most populations were positively associated with three or more of the signatures (Fig. 1G). Both FOLR2+ and SPP1+MARCO+ macrophages showed high overlap with lipid-associated TAM (LA-TAM) gene signatures, which was consistent with our gene ontology analysis. SPP1+MARCO+ macrophages resembled angio-TAMs and alveolar resident-tissue macrophage (RTM)-like TAMs, which express genes associated with angiogenesis and are enriched in hypoxic regions in multiple human cancer types (23). CXCL10+ macrophages showed the greatest overlap with Prolif-TAMs. Furthermore, IL1B+ macrophages were associated with Inflam-TAMs and Interferon (IFN)-TAMs. Overall, these analyses support the idea that TAM populations have unique transcriptional profiles and distinct roles within the thyroid cancer TME.

### Macrophage abundance differs based on thyroid histology

The thyroid cancer scRNA-seq atlas was utilized to explore macrophage abundance in paratumor, PTC, and ATC samples (Fig. 2A-C). First, when comparing each macrophage population to total macrophages, IL1B+ macrophages made up nearly half of all macrophages in paratumor samples but a progressively smaller share in PTC and ATC. FOLR2+ macrophages increased in tumor samples, accounting for more than half of all macrophages in ATC. SPP1+MARCO+ macrophage proportions were similar in both PTC and ATC but were increased over paratumor. CXCL10+ macrophage percentages were similar across tissue types (Fig. 2B; Supplemental Figure 3A). Differential abundance analysis of the scRNA-seq data of each macrophage population compared to all cells revealed that FOLR2+, SPP1+MARCO+, and CXCL10+ macrophage percentages were higher in malignant samples compared to paratumor samples. IL1B+ macrophages accounted for a greater fraction of all profiled cells in PTC compared to paratumor (Fig. 2C, Supplemental Figure 3B). Milo analysis was also used to assess differential abundance of macrophage neighborhoods in our scRNA-seq samples (30). We observed increased abundance of FOLR2+ macrophages in ATC and increased abundance of IL1B+ macrophages in PTC and paratumor samples (Fig. 2D).

**Figure 2:**
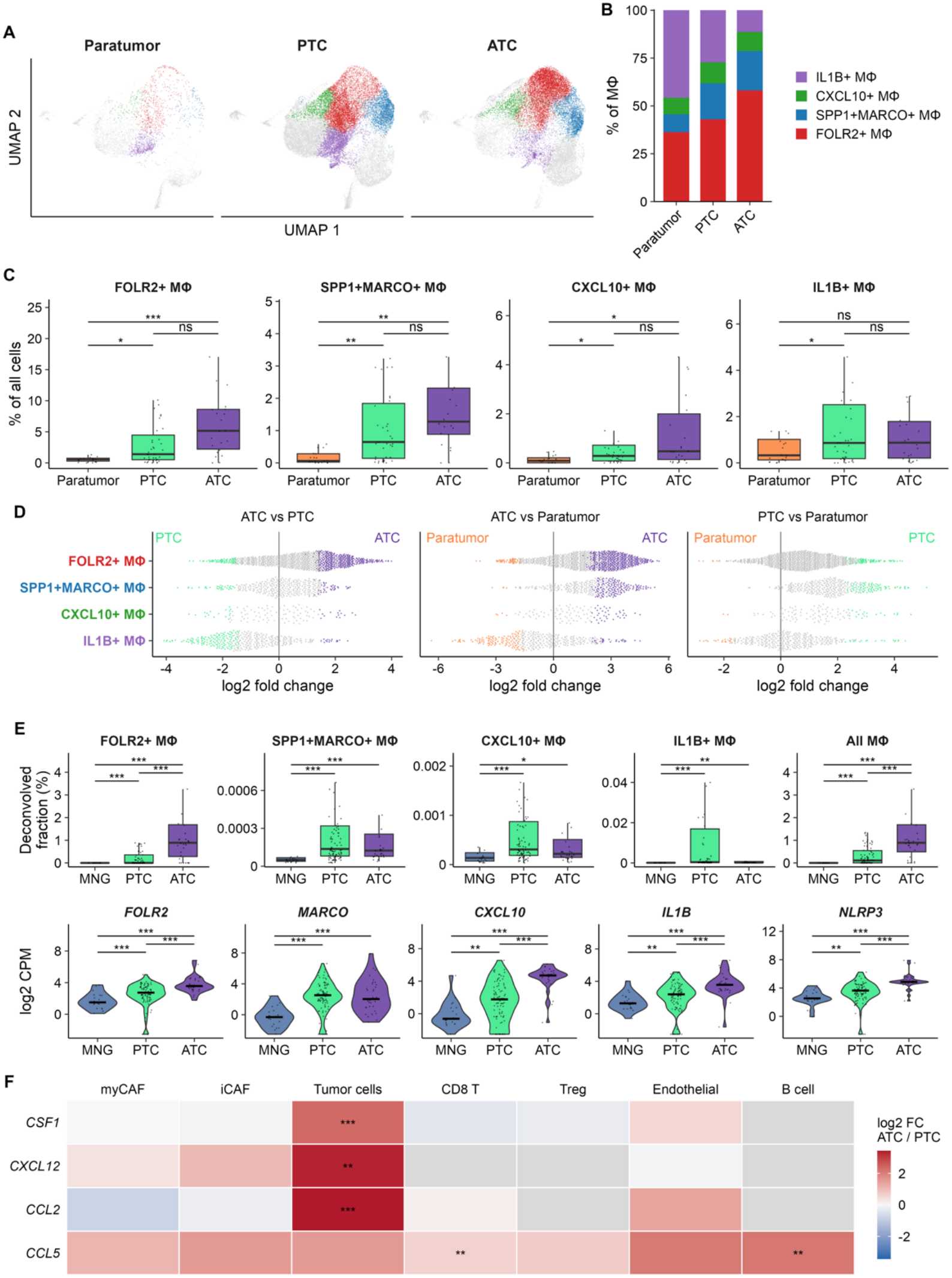
Distinct macrophage populations differ in their distribution across thyroid tumor histologies. a) UMAP of myeloid populations split by histology (paratumor, PTC, and ATC). The four macrophage populations are highlighted: FOLR2+ (red), SPP1+MARCO+ (blue), CXCL10+ (green), IL1B+ (purple). Other myeloid cells are marked in grey. b) Stacked bar plot showing relative percentage of each macrophage population among the four macrophage populations from all samples of each histology, with FOLR2+ (red), SPP1+MARCO+ (blue), CXCL10+ (green), and IL1B+ (purple). c) Box-and-whisker plots of proportion of each macrophage subpopulation compared to all cells in the atlas across distinct histologies (paratumor (orange), PTC (green), ATC (purple)). Each point reflects the proportion in each sample. Statistical significance was identified using sccomp, Posterior FDR ***<0.001, **<0.01, *<0.05. d) Beeswarm plots depicting differential abundance of macrophage populations between ATC and PTC, ATC and paratumor, and PTC and paratumor samples. Milo-defined k-nearest-neighbor neighborhoods were tested for differential abundance and annotated by macrophage population. Each dot represents a neighborhood, and colored dots indicate significant differential abundance (spatial FDR < 0.1). Orange, green, and purple denote neighborhoods enriched in paratumor, PTC, and ATC samples, respectively. e) Box plots of bulk RNA sequencing of VUMC/UW cohort of BayesPrism deconvolution of FOLR2+, SPP1+MARCO+, CXCL10+, IL1B+ macrophages, and all macrophages in MNG (blue), PTC (green), and ATC (purple) on top and single-gene expression of *FOLR2, MARCO, CXCL10*, *IL1B,* and *NLRP3* in MNG, PTC, and ATC on bottom. Each point is one specimen. Deconvolved fractions: pairwise two-sided Wilcoxon rank-sum tests with Benjamini-Hochberg adjustment within each population. Single genes (log2 CPM): Kruskal-Wallis test followed by pairwise Wilcoxon rank-sum tests with Benjamini-Hochberg adjustment. f) Heat map of the log2-fold change in expression between ATC and PTC (ATC/PTC) of CSF1, CXCL12, CCL2, and CCL5 within each cell type of the scRNA-seq atlas (myCAF, iCAF, tumor cells, CD8+ T cells, Tregs, endothelial cells, and B cells). Tumor cells are PTC cells in PTC samples and ATC cells in ATC samples. For each sample, counts from all cells of a cell type were summed (pseudobulk; cell types with at least 20 cells in a sample). Differential expression was tested with edgeR quasi-likelihood F tests, and P values were adjusted with the Benjamini-Hochberg method. Red, higher in ATC; blue, higher in PTC; gray, not tested (too few counts). FDR ***<0.001, **<0.01, *<0.05.

Finally, as differences in tumor sampling and cell survival can make single-cell sequencing data unreliable for cellular abundance analysis, we confirmed macrophage subset enrichment using our previously described VUMC/UW bulk RNA sequencing cohort with clinical data (14,19). Deconvolution of these data with BayesPrism analysis for each macrophage population showed a similar pattern to the scRNA-seq analysis for FOLR2+ and IL1B+ macrophages. SPP1+MARCO+ and CXCL10+ macrophages increased from benign multinodular goiter (MNG) to tumor but showed no difference between PTC and ATC (Fig. 2E). However, given the low cell fraction of the deconvolved TAM populations in bulk sequencing, we also sought to confirm these trends with single gene expression. Both *FOLR2* and *MARCO* gene expression were highly reliable markers of their respective TAM subsets, whereas *CXCL10, IL1B,* and *NLRP3* were more nonspecific (Supplemental Figure 3C-D). *FOLR2* expression was highest in ATC and lowest in MNG, supporting the single-cell abundance data. *MARCO* expression was increased similarly in both ATC and PTC compared to MNG (Fig. 2E). As the difference between paratumor (samples adjacent to tumor) and MNG (samples from patients without cancer) can be striking in some datasets, the alignment of the bulk and scRNA-seq data supported the macrophage enrichment findings.

To explore drivers of overall increased TAM infiltration in ATC, we compared expression of key chemokine and macrophage survival genes by endothelial cells, inflammatory CAFs (iCAFs), myofibroblastic CAFs (myCAFs), lymphocytes, and tumor cells in the scRNA-seq atlas between ATC and PTC. Chemokines/cytokines involved in macrophage recruitment, such as *CXCL12*, *CCL2*, and *CCL5*, were higher in ATC across several cell types, particularly tumor cells (Fig. 2F). *CSF1* expression, which supports macrophage survival, was also higher in ATC tumor cells than in PTC tumor cells (FDR = 7.85E-07) (41). The increase in macrophage-promoting signals from cells within the TME of ATC may help explain the increase in macrophage infiltration seen in these tumors.

### FOLR2+ macrophages interact with CAFs distinctly in PTC and ATC

FOLR2+ macrophages have been defined as tissue-resident populations in both healthy and cancerous tissues (35). Their functional significance as pro- or anti-tumorigenic depends on their anatomic niche and interacting cell types (42). Therefore, we assessed the spatial localization and functional interactions of FOLR2+ macrophages in PTC and ATC using spatial transcriptomics and multiplex IF. The 10x Genomics Visium Spatial Platform was used to generate spatial transcriptomic data on 28 thyroid cancer samples (8 pediatric PTCs, 5 adult PTCs, and 15 ATC samples, 8 of which spatially capture PTC transformation into ATC). Across all spatial samples, FOLR2+ macrophages were, on average, located significantly farther from tumor-enriched spots than SPP1+MARCO+ macrophages (Fig. 3A).

**Figure 3:**
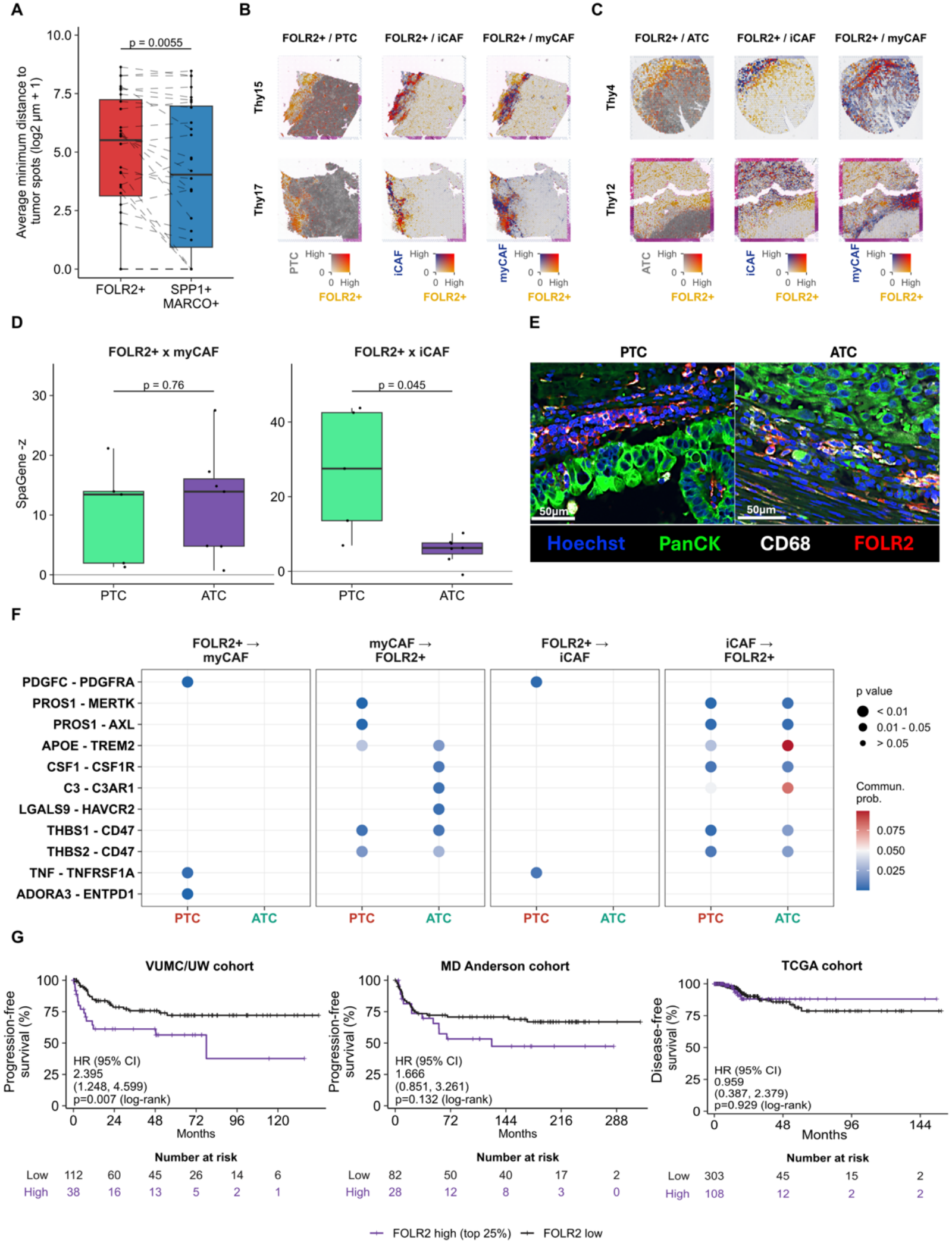
FOLR2+ macrophages associate with cancer-associated fibroblasts in PTC and ATC. a) Box plots showing the average minimum Euclidean distance (log2(µm + 1)) from FOLR2+ and SPP1+MARCO+ macrophage-enriched Visium spots (RCTD-inferred cell-type proportion ≥10%) to the nearest tumor-enriched spot (RCTD-inferred PTC + ATC proportion ≥10%), averaged within each tissue section. Each point represents one tissue section (n = 28). Any sample that did not surpass the 10% threshold was excluded. Statistical significance was determined using a paired t-test. b) Representative spatial transcriptomic maps of adult PTC samples (Thy15, Thy17). Black denotes the RCTD-inferred proportion of PTC. Blue denotes the RCTD-inferred proportion of iCAF and myCAF cells in each Visium spot (27), orange denotes the RCTD-inferred proportion of FOLR2+ macrophages, and red represents regions of overlap between the two populations. c) Representative spatial transcriptomics plots of adult ATC samples (Thy4, Thy12). Black denotes the RCTD-inferred proportion of ATC. Blue denotes the RCTD-inferred proportion of iCAF and myCAF cells in each Visium spot (27), orange denotes the RCTD-inferred proportion of FOLR2+ macrophages, and red represents regions of overlap between the two populations. d) Box plots of SpaGene co-localization z-scores of FOLR2+ macrophages with myCAFs and with iCAFs, comparing PTC (n = 5) vs ATC (n = 7) tissue sections. Each dot represents one tissue section. Statistical significance was determined using Welch’s t-test. e) Representative multiplex immunofluorescence images of PTC and ATC samples. PanCK in green, Hoechst in blue, CD68 in white, FOLR2 in red. f) Dot plots of selected CellChat-inferred ligand-receptor interactions comparing ATC and PTC samples. Interactions between FOLR2+ macrophages and myCAFs or iCAFs are shown in both sender and receiver directions. Dot size denotes the permutation P value of each interaction and color denotes communication probability, both computed separately within ATC and within PTC samples. g) Progression-free survival of VUMC/UW cohort (left) and MD Anderson cohort (middle), and Disease-free survival of TCGA cohort (right) survival curves showing all the cohorts split into FOLR2-high/low by 75th percentile.

Next, we evaluated the localization of FOLR2+ macrophages with different stromal populations, specifically myCAFs and iCAFs. In representative PTC and ATC samples, spatial plots demonstrated that FOLR2+ macrophages co-localized with both myCAF and iCAF populations (Fig. 3B-C; Supplemental Figure 4A). However, when directly comparing the SpaGene co-localization coefficients of CAF populations and FOLR2+ macrophages between PTC and ATC, we observed a significant decrease in the co-localization of FOLR2+ macrophages and iCAFs in ATC (P=0.045) while the co-localization of FOLR2+ macrophages and myCAFs remained (Fig. 3D). The localization between FOLR2+ macrophages and stroma was consistent using multiplex IF as well. In both PTC and ATC samples, we observed the presence of FOLR2+ macrophages in PanCK-negative stromal regions surrounding tumor nests (Fig. 3E).

Given the spatial co-localization of FOLR2+ macrophages and CAF populations in both PTC and ATC tumors, we sought to better understand their possible interactions. Ligand–receptor inference suggested that FOLR2+ macrophage-CAF communication differed by histology. In PTC, signaling was predicted to be bidirectional and reciprocal. FOLR2+ macrophages were predicted to provide growth factor support to CAFs through *PDGFC– PDGFRA*, whereas myCAFs signaled to FOLR2+ macrophages through efferocytosis-associated ligands *PROS1–MERTK* and anti-inflammatory ligands *APOE–TREM2* and *THBS1/2-CD47* (43,44). Additionally, myCAF production of adenosine via *ENTPD1* and signaling of FOLR2+ macrophages through the *ADORA3,* which causes immunosuppression of macrophages, was seen only in PTC (Fig. 3F) (45). In ATC, signaling was largely unidirectional from CAFs to FOLR2+ macrophages. Macrophage-derived *PDGF* and *TNF* signaling were largely lost, and CAF-derived signals predominated. In addition to the maintenance of *PROS1-MERTK* and *THBS1/2-CD47* signaling and stronger *APOE-TREM2* signaling in ATC, signals that promoted macrophage survival (*CSF1–CSF1R*), activated complement (*C3–C3AR1*), and checkpoint signals (*LGALS9–HAVCR2*) were identified in ATC.

FOLR2+ macrophages showed a similar histology-dependent interaction with T cells. In PTC, FOLR2+ macrophages co-localized with T cells and were predicted to signal to CD8+ T cells and Tregs through *TNF–TNFRSF1B* (Supplemental Figure 4B–C). In ATC, co-localization with T cells was reduced, and predicted FOLR2+ macrophage-CD8+ T cell interactions involved more inhibitory signals such as *CD86-CTLA4* and *NECTIN2-TIGIT* (Supplemental Figure 4B– C).

We next evaluated the association of these FOLR2+ TAMs with outcome across three bulk RNA-seq cohorts: the VUMC/UW, TCGA, and MD Anderson cohorts. In the VUMC/UW cohort, which contains malignant samples from a range of thyroid cancers including aggressive PTC and ATC samples, high *FOLR2* expression was associated with lower progression-free survival (PFS) (HR 2.395, 95% CI 1.248-4.599; P = 0.007) and overall survival (OS) (HR 3.295, 95% CI 1.53-7.097; P = 0.001). In contrast, in bulk RNA-seq cohorts (MD Anderson and TCGA) with only PTC samples, *FOLR2* expression was not strongly associated with outcome (PFS: MD Anderson: HR 1.666, 95% CI 0.851-3.261; P = 0.132; TCGA: HR 0.959, 95% CI 0.387-2.379; P = 0.929; OS: MD Anderson: HR 1.817, 95% CI 0.942-3.504; P = 0.07; TCGA: HR 0.264, 95% CI 0.035-2.022; P = 0.168) (Fig. 3G; Supplemental Figure 5A). Together with our previous data showing enrichment of FOLR2+ macrophages in ATC, these data suggested that elevated expression of *FOLR2* in highly lethal ATC may be driving the association with survival. In addition, the signaling differences between FOLR2+ macrophages in ATC and PTC may play a role in the association between outcome and FOLR2+ macrophages in cohorts that include ATC samples.

### MARCO Expression is Associated with Poor Outcome in PTC and SPP1+MARCO+ macrophages localize with necrotic regions in ATC

Our abundance analyses showed no significant differences in the abundance of SPP1+MARCO+ macrophages between PTC and ATC (Fig. 2C). We confirmed this finding by quantifying the number of MARCO+CD68+ cells in IF samples (Fig. 4A). We next assessed TAM localization using Visium samples. SPP1+MARCO+ macrophages localized closer to tumor cells than FOLR2+ macrophages (Fig. 3A) and did not differ significantly in their distance from myCAFs compared to iCAFs across samples (Fig. 4B). Representative Visium slides showed that SPP1+MARCO+ macrophages were found near tumor cells (Fig. 4C). However, when quantifying co-localization scores, SpaGene scores between SPP1+MARCO+ macrophages and tumor cells were low, suggesting that these cells lie near, rather than within, tumor-dense regions (Supplemental Figure 6A).

**Figure 4:**
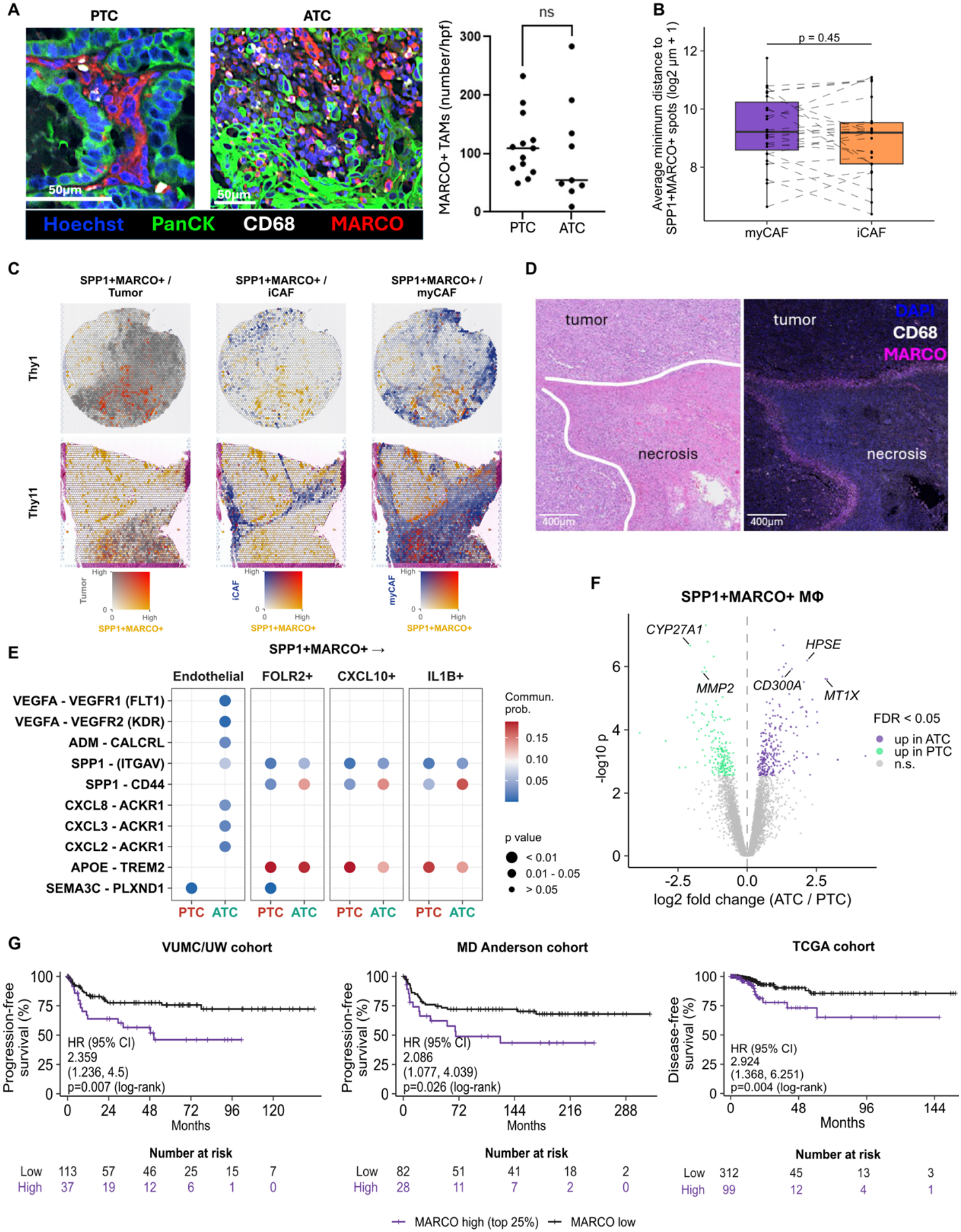
SPP1+MARCO+ macrophages localize near necrotic areas in ATC. a) Representative multiplex immunofluorescence images of PTC (n = 13) and ATC (n = 9) showing Hoechst in blue, PanCK in green, CD68 in white, and MARCO in red; and quantification of MARCO+ TAMs in PTC vs ATC, with significance tested with Mann-Whitney test (hpf = high power field, ns = not significant). b) Box plot showing average minimum Euclidean distance (log (µm + 1)) from myCAF- and iCAF-enriched spots (RCTD-inferred proportion ≥10%) to the nearest SPP1+MARCO+ macrophage-enriched spot (RCTD ≥10%), averaged within each tissue section. Each dot represents one tissue section (n = 24). Any sample that did not surpass the 10% threshold was excluded. P value from a paired t-test. c) Representative spatial transcriptomic maps of adult mixed PTC/ATC samples (Thy1, Thy11). Black denotes RCTD-inferred proportion of tumor. Blue denotes the RCTD-inferred proportion of iCAF and myCAF cells in each Visium spot, orange denotes the RCTD-inferred proportion of SPP1+MARCO+ macrophages, and red represents regions of overlap between the two populations (27). d) Representative immunofluorescence and H&E images of ATC showcasing tumor necrosis, where Hoechst is in blue, CD68 in white and MARCO in pink. e) Dot plots of selected CellChat-inferred ligand-receptor interactions comparing ATC and PTC samples. Interactions between SPP1+MARCO+ macrophages and endothelial cells as well as other TAM groups are shown in the sender direction. Dot size denotes the P value of each interaction, computed separately within ATC and within PTC samples, whereas color denotes communication probability. f) Volcano plot depicting differential gene expression of SPP1+MARCO+ macrophages in PTC (green) compared to ATC (purple). Colored points indicate FDR < 0.05, with selected genes shown on graphs. g) Progression-free survival of VUMC/UW (left) and MD Anderson (center) and Disease-free survival TCGA cohort (right) survival curves showing each cohort split into MARCO-high/low by 75th percentile.

Though abundances were similar, IF showed the localization of MARCO+CD68+ macrophages along the edges of necrotic tissue in ATC but not PTC (Fig. 4D). Consistent with their localization near necrotic tissue, SPP1+MARCO+ macrophages in ATC had increased ligand-receptor signaling through hypoxia-responsive and pro-angiogenic ligands (*SPP1, VEGFA*, and *ADM*) mainly to endothelial cells and other macrophages (Fig. 4E). This supports the alignment observed between SPP1+MARCO+ macrophages and the Angio-TAM population by Ma, et al (23). Additionally, they produced neutrophil-recruiting chemokines (*CXCL8, CXCL2, CXCL3*) in ATC. Neutrophil infiltration is a known histological feature of ATC (46). In contrast to ATC, PTC does not exhibit necrosis or extensive neutrophil infiltration.

SPP1+MARCO+ macrophages in PTC were prevalent in fibrovascular cores (Fig. 4A), and their predominant signaling to endothelial cells was via *SEMA3C-PLXND1* interactions, which inhibit angiogenesis (Fig. 4E) (47). In both histologies, SPP1+MARCO+ macrophages were predicted to signal to other macrophage populations through *SPP1–CD44* and *APOE–TREM2* (Fig. 4E). Differential expression analysis also showed that SPP1+MARCO+ macrophages from PTC and ATC differed transcriptionally. Those from PTC expressed elevated levels of genes involved in cholesterol metabolism (*CYP27A1)* and matrix remodeling (*MMP2*). In contrast, SPP1+MARCO+ macrophages from ATC expressed higher levels of genes associated with dead-cell recognition (*CD300A*), matrix degradation (*HPSE*), and cellular stress (*MT1X*) (Fig. 4F). Taken together, these findings suggest that SPP1+MARCO+ TAMs in PTC and ATC differ in their localization, gene expression, and cellular interactions.

Survival analysis across the three bulk sequencing cohorts showed that *MARCO* expression was significantly associated with shorter PFS and OS in the VUMC/UW cohort (PFS: HR 2.359, 95% CI 1.236-4.5; P = 0.007; OS: HR 3.079, 95% CI 1.438-6.593; P = 0.002), MD Anderson cohort (PFS: HR 2.086, 95% CI 1.077-4.039; P = 0.026; OS: HR 2.146, 95% CI 1.113-4.139; P = 0.02), and TCGA cohort (PFS: HR 2.924, 95% CI 1.368-6.251; P = 0.004; OS: HR 3.192, 95% CI 1.118-9.114; P = 0.022) (Fig. 4G; Supplemental Figure 5B-C). While this was expected in the heterogeneous VUMC/UW cohort that includes ATC, this association with outcome was observed even in PTC-only MD Anderson and TCGA cohorts, the latter composed predominantly of low-risk PTC. This suggests that *MARCO* may not only appear in more aggressive diseases like ATC but also stratify aggressiveness in PTC.

### CXCL10+ macrophages are associated with lymphocytic infiltrate in thyroid cancer

The chemokines CXCL10 and CXCL9 are known to recruit CXCR3+ T cells, and macrophage-derived CXCL9/10 has been linked to effective anti-tumor immunity in other cancers (5). To more closely examine CXCL10+ macrophages in thyroid cancer, we evaluated their location, gene expression, and ligand-receptor interactions. CXCL10+ macrophages were localized closer to tumor cells than IL1B+ macrophages across Visium samples (Fig. 5A).

**Figure 5:**
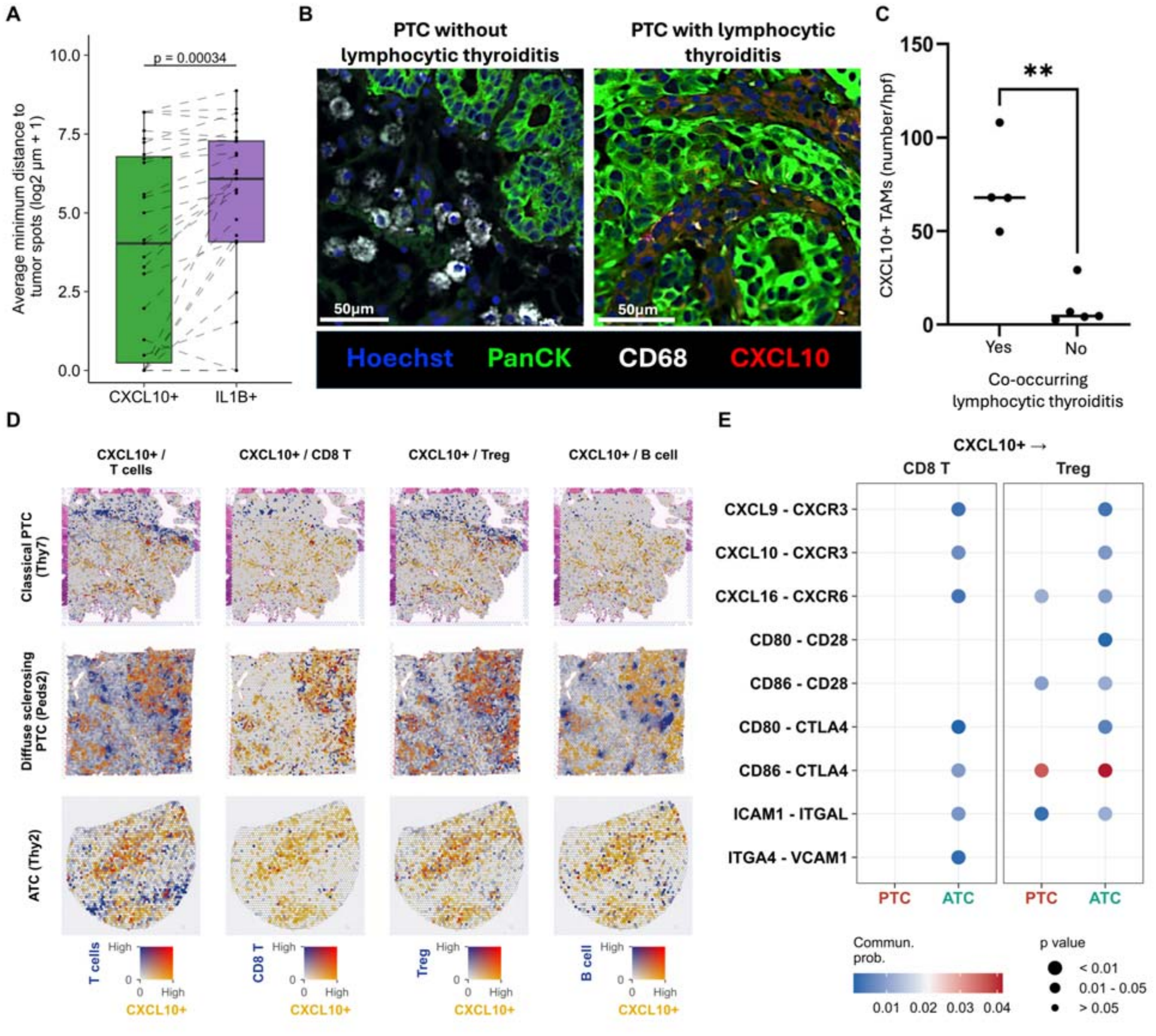
CXCL10+ macrophages co-localize with T cells. a) Box plots of spatial transcriptomics samples showing the average minimum Euclidean distance (log (µm + 1)) from CXCL10+ and IL1B+ macrophage-enriched spots (RCTD-inferred proportion ≥10%) to the nearest tumor-enriched spot (RCTD-inferred PTC + ATC proportion ≥10%), averaged within each tissue section. Each point represents one tissue section (n = 26). Any sample that did not surpass the 10% threshold was excluded. Statistical significance was determined using a paired t-test. b) Representative multiplex immunofluorescence image of PTC without (n = 5) and with co-occurring lymphocytic thyroiditis (n = 4) showing Hoechst in blue, PanCK in green, CD68 in white, and CXCL10 in red. c) Quantification from IF of CXCL10+ macrophage numbers between PTC with (n = 4) and without co-occurring lymphocytic thyroiditis (n = 5). Significance was determined by unpaired t-test with Welch’s correction (P = 0.0086). d) Representative spatial transcriptomic maps of classical PTC samples (Thy7), diffuse-sclerosing PTC (Peds2), and ATC (Thy2) samples. Blue denotes the RCTD-inferred proportion of pan-T cells, CD8+ T cells, Treg, and B cells in each Visium spot, orange denotes the RCTD-inferred proportion of CXCL10+ macrophages, and red represents regions of overlap between the two populations (27). e) Dot plots of selected CellChat-inferred ligand-receptor interactions comparing ATC and PTC samples. Interactions among CXCL10+ macrophages and CD8+ T cells and Tregs are shown in the sender direction. Dot size denotes the P value of each interaction, computed separately within ATC and within PTC samples, whereas color denotes communication probability.

Additionally, consistent with literature in other tumor types, CXCL10+ macrophages were enriched in lymphocyte differentiation programs in our gene ontology analysis (Fig. 1F) (48). We also utilized IF to quantify differences between samples with or without co-occurring lymphocytic thyroiditis, a diagnosis associated with highly inflammatory phenotypes.

Quantification of these samples demonstrated enrichment of these relatively rare CXCL10+ macrophages in four PTC samples with co-occurring lymphocytic thyroiditis (Fig. 5B-C). We then utilized spatial transcriptomics to assess the co-localization of CXCL10+ macrophages with specific lymphoid subsets including CD8+ T, Treg, and B cells. We observed that ATC and diffuse-sclerosing PTC samples, both more associated with inflammatory processes, show a similar pattern of CXCL10+ macrophage co-localization with T cells, particularly Treg cells, and not with B cells. Even in adult PTC samples, where lymphocyte infiltration was lower overall and mostly confined to the periphery, there was spatial co-localization between CXCL10+ TAMs and T cell subsets (Fig. 5D, Supplemental Figure 6B).

To further assess the relationship between CXCL10+ macrophages and lymphocytes, we performed ligand-receptor interaction studies. CXCL10+ macrophages had a lymphocyte-engaging signaling profile, particularly in ATC, including *CXCL9/10–CXCR3* and *CXCL16–CXCR6* chemokine axes as well as *ICAM1–ITGAL* and *ITGA4-VCAM1* adhesion molecules to CD8+ T cells and Tregs. Signaling also occurred through *CD80/CD86–CD28* co-stimulation to Tregs, along with *CD80/86–CTLA4* interactions with CD8+ T cells and Tregs. Together, these interactions were consistent with their enrichment in lymphocyte-rich samples (Fig. 5E, Supplemental Figure 6C).

### IL1B+ macrophages reside in a tumor-distant niche adjacent to iCAFs

IL-1β is a potent inflammatory cytokine that can promote chronic inflammation and tumor growth in some cancers (7). IL1B+ macrophages have recently been described within iCAF niches in head and neck cancer, and IL-1 signaling is essential for inducing fibroblasts to adopt an iCAF phenotype (38,49). Because iCAFs reside in tumor-distant stroma in thyroid cancer and IL1B+ macrophages are tumor-distant compared to CXCL10+ macrophages, we examined whether IL1B+ macrophages, which scored highest for an inflammatory TAM signature, shared a niche with iCAFs (19). Utilizing spatial transcriptomics, we observed that IL1B+ macrophages localized closely to both iCAFs and myCAFs in PTC but primarily with iCAFs in ATC (Fig. 6A-B). Additionally, iCAFs were significantly closer to IL1B+ macrophages than myCAFs or tumor cells across all Visium sections (Fig. 6C), revealing a close relationship between iCAFs and IL1B+ macrophages in thyroid cancer. Multiplex IF staining for NLRP3, an intracellular protein enriched in IL1B+ TAMs, was consistent with the presence of these macrophages in stromal regions in PTC and ATC samples (Fig. 6D).

**Figure 6:**
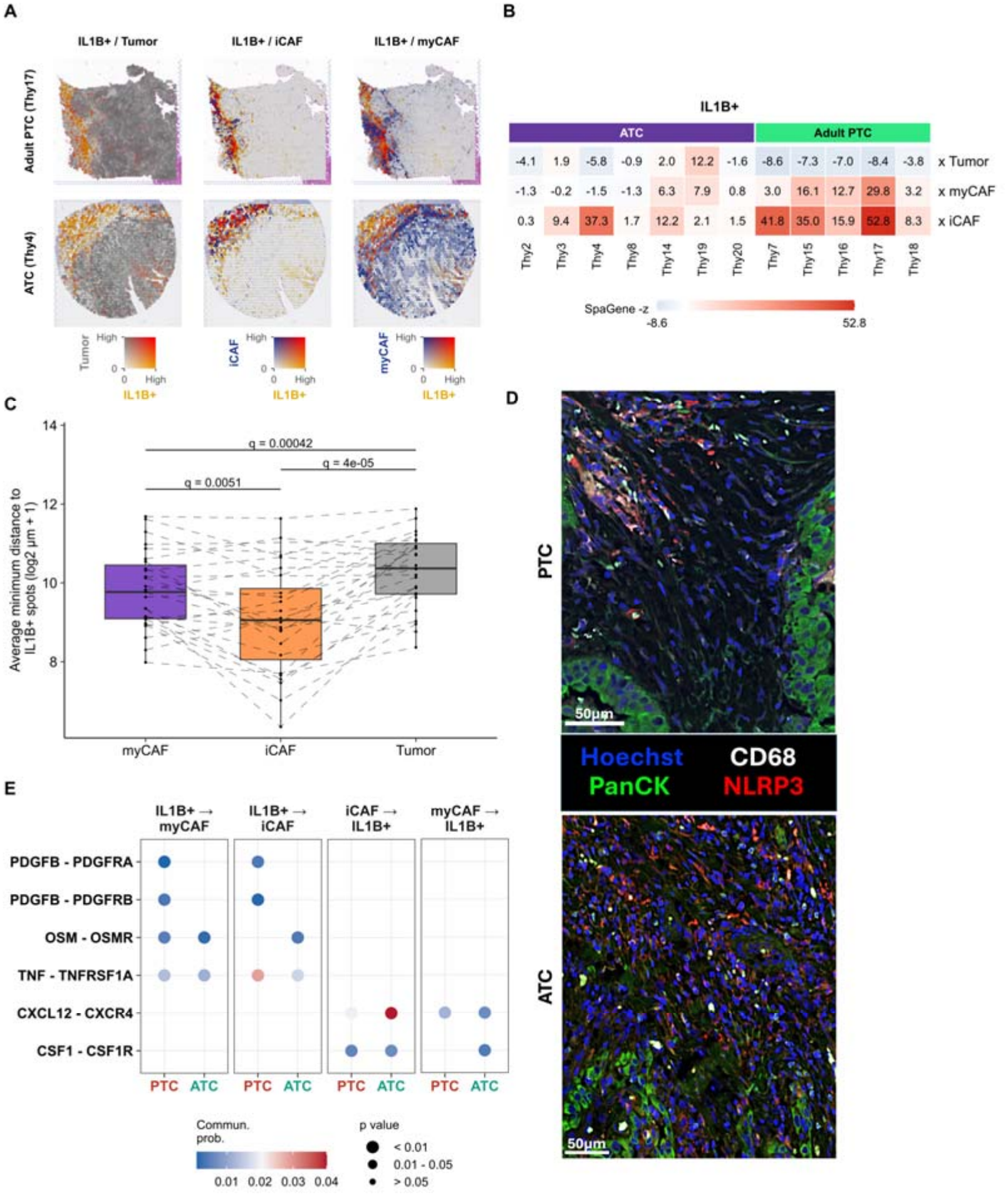
IL1B+ macrophages associate with iCAFs outside of tumor nests in PTC and ATC. a) Representative spatial transcriptomic maps of PTC (Thy17) and ATC (Thy4). Black denotes RCTD-inferred proportion of tumor. Blue denotes the RCTD-inferred proportion of iCAFs and myCAFs in each Visium spot, orange denotes the RCTD-inferred proportion of IL1B+ macrophages, and red represents regions of overlap between the two populations (27). b) SpaGene co-localization analysis of PTC samples (n = 5), labeled with green, and ATC samples (n = 7), labeled with purple, based on top 5% of spots by RCTD-inferred proportion for each cell type in each section. Co-localization z-scores are shown for IL1B+ macrophages with tumor cells, myCAFs, and iCAFs. Positive z-scores indicate greater spatial overlap than expected under random distribution. c) Box plots of the average minimum Euclidean distance (log (µm + 1)) from myCAF-, iCAF-, and tumor-enriched spots (RCTD-inferred proportion ≥10%) to the nearest IL1B+ macrophage-enriched spot (RCTD ≥10%), averaged within each tissue section. Each dot represents one tissue section (n = 24). Any sample that did not surpass the 10% threshold was excluded. Q values from paired t-tests with Benjamini-Hochberg adjustment. d) Representative IF images of PTC and ATC samples, with Hoechst in blue, PanCK in green, CD68 in white, and NLRP3 in red. e) Dot plots of selected CellChat-inferred ligand-receptor interactions showing ATC vs PTC samples for IL1B+ macrophage interactions with myCAFs and iCAFs, myCAFs with IL1B+ macrophages, and iCAFs with IL1B+ macrophages. Dot size represents the P value of each interaction, computed separately within ATC and within PTC samples. Color represents communication probability.

We next used ligand-receptor interaction studies to show that in PTC, IL1B+ macrophages signaled to both myCAFs and iCAFs through *PDGFB–PDGFRA/B*, a CAF survival signal, and to myCAFs through *OSM–OSMR*, a driver of inflammatory fibroblast programs (50). In ATC, *PDGFB* signaling was lost, and IL1B+ macrophages engaged CAFs through inflammatory signals, such as *OSM* and *TNF* (Fig. 6E; Supplemental Figure 7A-B). Intriguingly, there were different CAF recipients for OSM signaling based on histology. In PTC, IL1B+ macrophages used *OSM* to signal to myCAFs; whereas in ATC, *OSM* signaled to iCAFs and myCAFs. Additionally, reciprocal signaling from iCAFs to IL1B+ TAMs occurred through *CXCL12–CXCR4*, a recruitment signal, and *CSF1–CSF1R*, a macrophage survival signal, primarily in ATC (Fig. 6E). Unlike FOLR2+ macrophages, IL1B+ macrophages maintained their signaling to CAFs in both PTC and ATC. iCAFs also maintained signaling to IL1B+ macrophages in ATC, suggesting that iCAFs recruit and provide survival signals to IL1B+ macrophages, whereas the IL1B+ macrophages produce a more inflammatory environment distant from tumor cells.

## Discussion

In this study, we used thyroid cancer single-cell sequencing datasets to comprehensively define four distinct macrophage populations across both differentiated and dedifferentiated thyroid cancers. The localization and phenotype of these macrophage subsets were evaluated using spatial transcriptomics, IF, and ligand-receptor interaction studies. Overall, we found that while all four TAM populations were present in both PTC and ATC samples, their gene expression, localization, and predicted interactions differed by tumor histology. Spatially, FOLR2+ and IL1B+ macrophages resided in tumor-distant stroma, whereas SPP1+MARCO+ and CXCL10+ macrophages localized closer to tumor cells. Importantly, in univariable analysis, *MARCO* expression was associated with poor outcome in differentiated PTCs, suggesting a potential role for these TAMs that warrants further study.

Previous studies in colon cancer have defined a population of SPP1+ TAMs that reside in areas of necrosis (22). In this study, we confirmed that SPP1+MARCO+ macrophages were similarly associated with necrotic areas in ATC and found that they produced pro-angiogenic factors and neutrophil-recruiting chemokines in ATC. While ATCs are highly aggressive and necrotic, well-differentiated PTCs are highly vascular and do not contain necrotic regions.

Surprisingly, despite the lack of necrosis, the abundance of SPP1+MARCO+ TAMs was similar between PTC and ATC. In addition to the distinct localization, there were also transcriptional differences in SPP1+MARCO+ macrophages between histologies. In PTC, these macrophages showed upregulation of cholesterol and matrix remodeling processes, whereas in ATC, greater cellular stress and cell-death recognition programs were observed. These findings suggest that SPP1+MARCO+ macrophages may share a common tumor-promoting program across histologies but also display histology-specific expression patterns in each tumor environment. In fact, the literature supports a tumor-promoting function of MARCO+ TAMs independent of their role in hypoxia and necrosis. In lung cancer, MARCO+ macrophages suppress anti-tumor immunity by promoting regulatory T cells and inhibiting cytotoxic lymphocytes (37).

Additionally, in breast cancer, 27-hydroxycholesterol, produced by CYP27A1 and highly expressed in our SPP1+MARCO+ macrophages in PTC samples, acts on myeloid cells to induce T-cell dysfunction (51). Together, these findings suggest that SPP1+MARCO+ macrophages may play distinct immunosuppressive roles in PTC and ATC that are necrosis independent. Additionally, in univariable analyses across three bulk RNA-seq cohorts, *MARCO* expression was associated with a worse outcome in PTC. Because antibodies targeting MARCO can reprogram TAMs and reduce tumor growth in preclinical models, this population may represent both a prognostic marker and a therapeutic target in thyroid cancer (52).

In addition to SPP1+MARCO+ TAMs, we defined a population of FOLR2+ macrophages that adopt distinct states depending on tumor histology, a pattern previously described in other cancers. For example, in luminal breast cancer, FOLR2+ macrophages are associated with CD8+ T-cell infiltration and predicted a favorable outcome, whereas in triple-negative breast cancer, FOLR2+ macrophages are associated with poor prognosis (35,53). We observed a similar distinction between PTC and ATC. In PTC, FOLR2+ macrophages resided with CAFs, and CellChat inferred bidirectional ligand-receptor interactions with both myCAFs and iCAFs. They also co-localized with T cells, and ligand-receptor inference predicted interaction with CD8+ T cells and Tregs. In ATC, FOLR2+ macrophages constituted a larger proportion of the macrophage compartment. In addition, their proximity to iCAFs and T cells decreased, and predicted signaling became unidirectional from CAFs to FOLR2+ macrophages. Furthermore, analysis of *FOLR2* expression in multiple thyroid cancer cohorts suggested an association with decreased PFS and OS when ATC patients were included in the analysis, but not within cohorts with only differentiated PTC. Together, these findings suggest that FOLR2+ macrophages occupy a stromal, T-cell-proximal niche in PTC but adopt a CAF-associated niche and immunosuppressive state in ATC. Consistent with this, *FOLR2* expression was associated with outcome only in cohorts that included ATC, suggesting that FOLR2+ macrophages mark the immunosuppressive environment of ATC rather than independently predicting outcome.

CXCL10+ macrophages, a TAM population that, to our knowledge, has not been previously identified in thyroid cancer, demonstrated a close association with T cells. IF analysis showed that CXCL10+ macrophages were increased in PTC samples with co-occurring lymphocytic thyroiditis, and spatial transcriptomics indicated co-localization with T cells in diffuse-sclerosing PTC and ATC. These immune-rich thyroid histologies often contain increased lymphocytes and may also contain tertiary lymphoid follicles (54). Ligand-receptor inference suggested that CXCL10+ TAMs in thyroid cancer interact with T cells through both costimulatory and inhibitory signals, suggesting that this interaction is not entirely inflammatory. Together, these findings suggest that CXCL10+ macrophages engage with T cells in a lymphocyte-rich microenvironment across distinct histologies.

Finally, we showed that IL1B+ macrophages were tumor-distant and were predicted to engage in reciprocal interactions with iCAFs in both PTC and ATC samples. In pancreatic cancer, both IL-1β-producing TAMs and iCAFs have been shown to play roles in immune modulation and tumor progression (7). In our analysis, we demonstrated that IL1B+ macrophages comprised a larger share of the macrophage compartment in paratumor specimens, whereas their deconvolved fraction was low in MNG. Their co-localization and predicted interactions with iCAFs suggest that IL1B+ macrophages contribute to a tumor-distant, inflammatory niche.

This study provides a comprehensive description of macrophage populations in thyroid cancer. However, there are several limitations. First, our functional interpretations are based on the overlap of gene expression with established gene signatures, spatial localization with other cell types within tumors, and predicted ligand-receptor interactions. *In vitro* and *in vivo* functional studies of the populations identified here are necessary to confirm these findings.

Additionally, thyroid cancer is a heterogeneous disease with distinct histological and genetic differences that make generalizations about TAM infiltration difficult. We chose to evaluate PTC, a histology with excellent outcome, and ATC, the most lethal thyroid cancer. However, there are many other thyroid cancer subtypes that were not evaluated within this study. Furthermore, our single gene expression analysis using *IL1B* and *CXCL10* was limited due to low-level production of these genes by several other cell types, limiting their specificity as single-gene biomarkers.

Similarly, bulk *MARCO* expression used for survival analysis was a surrogate for the SPP1+MARCO+ macrophage population rather than a direct measure of that subset, and the *MARCO*-outcome association was assessed in univariable models that has not been shown to be independent of stage, age, or histology. Spatial transcriptomic analysis within this study was limited by the lack of single-cell level spatial resolution in Visium samples. This limitation was partially overcome by the deconvolution of Visium spots. Finally, while TAMs are present in thyroid cancers, the specific macrophage subsets were infrequent compared to large tumor cells and CAF fractions. Therefore, downstream analyses of these populations in bulk cohorts and spatial plots were limited.

Understanding the diversity of macrophage phenotypes within highly lethal ATC is paramount for the development of new and effective therapeutics. TAMs shape the immune microenvironment in many ways and can greatly impact tumor progression. In other cancers, distinct TAM populations have been shown to aid in metastasis and angiogenesis or promote an immunosuppressive TME (3). Other TAM populations have been found to predict good prognosis and directly promote T cell infiltration (35,55). To date, most research on macrophages in thyroid cancer has relied on the classification of tumor-supporting TAMs as “M2-like” (14,56). While these studies are beneficial, they do not account for the nuances of TAM phenotypes that are now more widely recognized to exist *in vivo*. In this study, we defined four unique TAM populations and defined their abundance, localization, and spatial interactions in well-differentiated and dedifferentiated thyroid cancers. Our evaluation of how TAM populations localize and are predicted to interact within the TME provides a foundation for future functional analyses that could be leveraged for therapeutic benefit, such as using anti-MARCO antibodies that have been utilized in preclinical models (52). Future studies evaluating the function of these diverse TAM populations in relation to angiogenesis, phagocytosis, tumor promotion, metastasis, and therapeutic resistance will be crucial to our overall understanding of thyroid cancer aggression.

## Materials and Methods

### Single-cell RNA sequencing

#### Generation of single-cell atlas and clustering on the atlas

A single-cell atlas was generated as described previously (19). Briefly, raw count matrices from seven published thyroid cancer single-cell RNA-seq datasets were processed per sample in Seurat (v4.4.0). Cells with fewer than 200 detected genes, fewer than 500 total counts or more than 10% mitochondrial reads were excluded, and doublets predicted by scDblFinder were removed. Samples were integrated with fastMNN (SeuratWrappers) on the top 3,000 variable features, and the first 30 MNN dimensions were used for UMAP and clustering (resolution 0.6). Broad cell types (malignant and non-malignant thyrocytes, stromal, myeloid, NK/T, endothelial and B/plasma cells) were assigned based on the consensus of SingleR labels against the Human Primary Cell Atlas, copy number inference with CopyKAT, cell type labels from the original publications and canonical marker genes. Stromal and tumor cells were further subclustered as previously described (19). The atlas comprises a total of 423,733 cells from 81 samples.

### Subclustering of myeloid population

Cells annotated as myeloid in the atlas (n = 54,532) were subset and reprocessed independently of the atlas, so that highly variable genes and the batch correction reflected variation within the myeloid compartment. Counts were log-normalized (scale factor 10,000), and 3,000 highly variable genes were selected using the variance-stabilizing transformation method in Seurat (v4.3.0.1) (20). Batch effects were corrected with fastMNN (batchelor v1.22.0, through SeuratWrappers v0.3.1, in Seurat v5.5.0 and R v4.4.3), with each sample as a batch (21). A shared nearest-neighbor graph (k = 20) was built on the first 30 MNN dimensions and clustered with the Louvain algorithm at resolutions from 0.1 to 0.8; UMAP embeddings were computed on the same 30 dimensions. Two clusters at resolution 0.8 (1,166 cells) were removed because they were granulocytes rather than mononuclear phagocytes. They expressed neutrophil (FCGR3B, CSF3R, CXCR2) or mast cell (TPSAB1, TPSB2, CPA3, KIT) genes, formed groups separate from the other myeloid cells, and had few detected genes (median 470, against 2,194 in the final myeloid populations). The remaining 53,366 cells were re-integrated and re-clustered using the same parameters. The final clustering used a resolution of 0.5 (15 clusters).

Clusters were annotated from canonical marker genes and differentially expressed genes (see Marker genes and characterization of myeloid populations); dendritic cell and monocyte populations were named based on the markers of a pan-cancer atlas of tumor-infiltrating myeloid cells (9). Two clusters with the same FCN1+CD14+ monocyte markers were merged. Cells lying between clusters were identified by silhouette width on the 30 MNN dimensions (cluster R package). Groups of at least 50 cells whose closest cluster differed from their assigned cluster were reviewed for marker expression and UMAP, and 13 groups (3,812 cells) were reassigned to the closest cluster. Two clusters with low numbers of detected genes and counts and no marker genes (4,414 cells after reassignment) were removed. Two macrophage clusters that both expressed FOLR2 and were not separated by a consistent transcriptional program were merged into a single FOLR2+ macrophage population. This yielded 11 myeloid populations: cDC2, FCN1+CD14+ monocytes, FOLR2+ macrophages, SPP1+MARCO+ macrophages, CXCL10+ macrophages, IL1B+ macrophages, proliferating cells, FCN1+CD16+ monocytes, LAMP3+ cDC3, CLEC9A+BATF3+ cDC1 and multinucleated giant cells (clusters 0 to 10; 48,952 cells). Multinucleated giant cells (113 cells) originated from a single patient with ATC in one study and were excluded from downstream analyses, including all deconvolution references.

### Marker genes and characterization of myeloid populations

Each cluster was compared with all other myeloid cells, and genes higher in the cluster are listed in Supplemental Table 2 (detected in at least 10% of cells in either group, log2 fold change of at least 0.25, adjusted p < 0.05). Candidate marker genes for annotation were those also detected in at least 50% of cells of the cluster, with a log2 fold change of at least 0.5 and a difference in detection rate of at least 0.25 (annotation_marker column in Supplemental Table 2); these were considered together with canonical markers.

Signature gene sets for each myeloid population were derived from two comparisons on the full atlas: the population against all other myeloid cells and the population against all non-myeloid cells. Genes that were significant in both comparisons, detected in more than 50% of cells of the population and in fewer than 10% of non-myeloid cells, were ranked by log2 fold change against the other myeloid cells, and the top 30 were retained. For gene set enrichment analysis, each macrophage population was compared with the other macrophage populations (Wilcoxon test on cells of the four macrophage populations, no fold-change filter, genes detected in at least 1% of cells). Genes were ranked by the sign of the log2 fold change multiplied by -log10(p), and enrichment was tested using fgsea (v1.28.0) against the C5 (ontology) collection of MSigDB v2024.1, with a minimum gene set size of 15 and a fixed random seed. P values were adjusted using the Benjamini-Hochberg method within the collection. Gene Ontology biological process terms with an adjusted p below 0.05 were ranked by the absolute normalized enrichment score, and the top five per population were considered for display. Published macrophage signatures were scored per cell with AddModuleScore in Seurat on the RNA assay. For the Matusiak et al. populations (FOLR2+, SPP1+, CXCL9+ and IL1B+ macrophages), we kept the 50 genes with the highest log2 fold change per population (adjusted p < 0.05 and present in our data), so that all gene sets were the same size (22). Scores were computed on all myeloid cells. The consensus tumor-associated macrophage signatures and the resident-tissue macrophage-like signatures of Ma et al. were scored on the cells of the four macrophage populations; the mean score of each signature in each population was z-scored across the four populations (23). Expression of selected chemokine and growth factor genes was compared between ATC and PTC within each cell type. For each sample and cell type, raw counts from all cells of that type were summed into a pseudobulk profile (cell types with at least 20 cells in a sample), and ATC was compared with PTC as described in "Differential expression between ATC and PTC within macrophage populations." Tumor cells were PTC cells in PTC samples and ATC cells in ATC samples.

### Ligand-receptor interactions

Cell-cell communication was inferred with CellChat (v2.1.2) separately on all atlas cells from PTC samples (221,433 cells) and from ATC samples (98,991 cells), without subsampling (24). Myeloid cells carried their subcluster labels, T cells were annotated as CD4+ T, CD8+ T and regulatory T cells, and all other cells retained their atlas labels. The complete human CellChatDB (3,233 interactions, including non-protein signaling) was used. The average expression of each gene in each group was computed with the trimean (type = “triMean”), communication probabilities were not scaled by population size, and significance was assessed with 100 permutations of the cell labels. For the figures, selected ligand-receptor pairs between the macrophage populations and myofibroblastic CAFs, inflammatory CAFs, endothelial cells, CD8+ T cells, regulatory T cells and the other macrophage populations were shown for PTC and ATC side by side; for each histology, the dot color is the communication probability and the dot size the permutation p value of the interaction in that histology. For selected signaling pathways, pathway-level communication probabilities (interactions with a pathway permutation p value above 0.05 set to zero) are shown as chord diagrams, in which the width of a link is its share of the total communication of the cell type it connects.

### Differential expression between ATC and PTC within macrophage populations

For each macrophage population, the raw counts of the cells in each sample were summed into one pseudobulk profile, so that samples rather than cells were the replicates; profiles from fewer than 20 cells and paratumor samples were excluded. Genes were filtered with filterByExpr and normalized using the trimmed mean of M-values method in edgeR, and ATC was compared with PTC using the quasi-likelihood F test (robust dispersion estimation) under the design ∼ study + histology, so that the effect of histology was estimated within the studies that contained both histologies. Genes with a Benjamini-Hochberg adjusted p < 0.05 were considered differentially expressed; positive log2 fold changes indicated higher expression in ATC.

### Bulk RNA sequencing

Bulk RNA-seq raw counts from the VUMC/UW thyroid cohort (361 specimens) and The Cancer Genome Atlas (TCGA) thyroid cancer cohort (THCA) were deconvolved with BayesPrism (v2.0), using the single-cell atlas as reference. In the reference, myeloid cells carried their subcluster labels, and all other cells had their broad atlas labels (25). A maximum of 5,000 cells were sampled per cell type. Ribosomal, mitochondrial-ribosomal, mitochondrially encoded and MALAT1 genes, and genes detected in fewer than five cells, were removed from the reference, and only genes shared between reference and bulk data were used (outlier.cut = 0.01, outlier.fraction = 0.1). After the final Gibbs sampling, the posterior mean cell type fractions were used. The fractions of the FOLR2+, SPP1+MARCO+, CXCL10+ and IL1B+ macrophages were compared between diagnoses (multinodular goiter (MNG), papillary thyroid carcinoma (PTC) and anaplastic thyroid carcinoma (ATC)) in the VUMC/UW cohort, and between clinical groups (molecular class, risk group, local metastasis and other clinicopathologic features) in the malignant specimens of the VUMC/UW cohort and in TCGA THCA. For single-gene analyses in the VUMC/UW cohort, raw counts were normalized using the trimmed mean of M-values method in edgeR (v3.42.4) and converted to log2 counts per million (prior count 2) (26). *FOLR2, MARCO, CXCL10, IL1B, and NLRP3* expression were compared between MNG, PTC, and ATC specimens.

### Survival Analysis

Clinical follow-up data were available for 150 malignant VUMC/UW specimens, 110 PTCs from the MD Anderson cohort, and 398 PTCs from TCGA THCA (Disease-free survival was used as the progression endpoint for TCGA). In each cohort, specimens were split at the 75th percentile of FOLR2 or MARCO expression (top 25% vs. the rest), and survival analysis was performed as previously described (14, 19). Progression-free survival and overall survival were estimated using the Kaplan-Meier method and compared between the high- and low-expression groups using the log-rank test. Hazard ratios (HRs) with 95% confidence intervals (CIs) were estimated and displayed as forest plots for *FOLR2, MARCO, CXCL10, IL1B, NLRP3*, and *BRAF* mutations for the VUMC/UW and TCGA cohorts. Analyses assumed independence of survival times across subjects and noninformative censoring. The proportional hazards assumption was assessed using Schoenfeld residuals.

### Multiplex Immunofluorescence

A total of 22 PTC and ATC patient tissues from the VUMC thyroid cancer patient cohort were stained using 4-color immunofluorescence. Formalin-fixed paraffin-embedded (FFPE) tissue blocks were sectioned and mounted onto glass slides at the VUMC Translational Pathology Shared Resource (TPSR) core. Full tissue sections (5μm) were heated for 1 hour at 60°C and then deparaffinized in xylene and 200 proof ethanol. Antigen retrieval was performed using sodium citrate buffer (pH 6.0) for 45 minutes. After cooling, tissues were blocked with 1% bovine serum albumin (BSA) for 2 hours at room temperature. Unconjugated primary antibodies were added to 1% BSA and incubated overnight at 4°C. Slides were washed in 0.05% Tween 20 in PBS before secondary staining, Hoechst nuclear stain (1:1000), and any pre-conjugated primary antibodies (diluted in 1% BSA) were added and incubated at 37°C for 1 hour. Slides were washed again and then mounted with ProLong™ Gold Antifade Mountant (Invitrogen, P36930). All slides were scanned at 20x magnification using the Olympus SLIDEVIEW VS200 slide scanning microscope. QuPath v0.6.0 was used for viewing and analyzing images.

Supplemental Table 1 contains a list of all the antibodies with the concentrations used. Multiplex IF images were then quantified by counting four sections per sample using three independent counters and averaging the four for each sample. Statistical analyses were performed as described in the figure legends.

### 10x Visium spatial transcriptomics

#### Platform

Spatial transcriptomics data were generated using the Visium Spatial Gene Expression for FFPE tissue platform (v1; 10x Genomics), as described previously (19).

### FFPE block selection and sequencing

Visium data from 28 FFPE thyroid tumor blocks, generated and published previously (19), were analyzed, grouped by histology as pediatric PTC (n = 8), adult PTC (n = 5), mixed PTC/ATC (n = 8), and ATC (n = 7). Tumor regions were selected by pathologist review to capture areas of progression from PTC to ATC and areas of mixed tumor and stroma.

### Sample processing and sequencing

FFPE sections of 5 µm were placed on Visium Gene Expression Slides (Visium Spatial Gene Expression Slide Kit, PN-1000188), then stained, imaged, and processed as described previously (19). The Visium Human Transcriptome Probe Set v1.0 was used, and libraries were sequenced on an Illumina NovaSeq 6000.

### Data processing

FASTQ files and 20x image scans were processed with Space Ranger (v2.0.0; 10x Genomics), and the outputs were loaded into Seurat with Load10X_Spatial.

### Cell type deconvolution of spatial barcodes

Each Visium section was deconvolved with Robust Cell Type Decomposition (RCTD) (spacexr v2.2.1) in full mode (doublet_mode = “full”), which allows any number of cell types per spot (27). The reference was the full single-cell atlas rather than the myeloid subset, so that spots dominated by thyrocytes, tumor cells or fibroblasts were not forced onto a myeloid label: myeloid cells carried their subcluster labels and all other cells had their broad labels. At most 5,000 cells per cell type were sampled (fixed seed), and cell types with fewer than 25 cells were excluded. Otherwise, default RCTD parameters were used. Cell type weights were normalized to sum to one in each spot; spots that RCTD could not fit were assigned a weight of zero.

For analyses of T cell subtypes, each section was deconvolved a second time with the same settings and a reference in which the T cells of the atlas were split into CD4+ T, CD8+ T and regulatory T cells, using the T cell annotation of the atlas; NK/T cells outside these T cell annotations maintained their atlas label. The total T cell weight of a spot was calculated as the sum of the CD4+ T, CD8+ T, and regulatory T cell weights.

### Spatial co-localization (SpaGene)

Co-localization between each macrophage population and tumor cells (the sum of the PTC and ATC weights), myofibroblastic CAFs and inflammatory CAFs was measured on the RCTD weights using SpaGene. Following the SpaGene framework (v0.1.0), the spots in the top 5% of weights of each cell type in a section were defined as the high set of that type (28). The neighborhood of a spot was the spot itself and its six nearest spots (the first hexagonal ring; edge spots were completed from the second ring). For each pair, the degree of a spot in one high set was the number of its neighbors in the other high set, and the score summarized the cumulative degree distribution of both sets. The score was compared with 500 random spot sets of the same sizes, and we report -z, the mean of the two directions of each pair, where positive values indicate more contact than expected by chance. Because random spot sets ignore spatial autocorrelation, per-section p values are anti-conservative and were not used; -z was compared between histologies across sections (see Statistics). Co-localization of the macrophage populations with CD8+ T, regulatory T and B cells, and with all T cells, was computed in the same way on the weights of the deconvolution with T cell subtypes described above.

### Distance between cell types

Distances were measured on the spot coordinates of each section (converted to µm). A spot was counted as positive for a cell type when its RCTD weight was above 0.1, and tumor spots were spots with a PTC plus ATC weight above 0.1. For each section and cell type, the distance from every positive spot to the nearest tumor spot was computed, and the mean of these minimum distances was taken as the distance between the cell type and tumor in that section. Similarly, the distance of myofibroblastic CAFs, inflammatory CAFs and tumor cells to a macrophage population was the mean, over the positive spots of the partner, of the distance to the nearest spot positive for that macrophage population; a spot positive for both counted as 0 µm. A sample without any positive spot for a cell type or had no distance for that cell type for the reference population (tumor spots, or the spots of the macrophage population) was excluded from the comparisons involving it. Distances were log2(µm + 1) transformed for display and testing (see Statistics).

### Statistics

Composition of the myeloid populations across histologies in the single-cell data was tested with sccomp (v2.2.0), using a beta-binomial model with histology as fixed effect and study as random effect (formula ∼ histology + (1 | study)), adjacent normal tissue as reference level, and cell counts per sample as input; all cells in a sample formed the denominator (29). The same model was also fitted on the four macrophage populations only, so that their proportions were relative to all macrophages in the sample. Differential abundance within the myeloid compartment was also tested at the level of cell neighborhoods with miloR (30). A k-nearest-neighbor graph (k = 30) was built on the 30 MNN dimensions, and neighborhoods were sampled from 10% of cells (refined sampling); samples with fewer than 20 myeloid cells were excluded. Neighborhood counts were tested with the design ∼ study + histology for ATC vs PTC, ATC vs paratumor and PTC vs paratumor, using total cells per sample for normalization (logMS) and graph-overlap weighting for the spatial FDR. Each neighborhood was assigned to the macrophage population comprising at least 70% of its cells (otherwise "mixed"), and neighborhoods with spatial FDR < 0.1 were considered differentially abundant.

In bulk RNA-seq, single genes were tested using the Kruskal-Wallis test across MNG, PTC and ATC, followed by pairwise two-sided Wilcoxon rank-sum tests with Benjamini-Hochberg correction across the pairs of each gene.

For spatial distances, two cell types were compared with paired t-tests on the log2-transformed distances across sections, with Benjamini-Hochberg correction within a panel when it held more than one comparison.

Unless stated otherwise, tests were two-sided, p values were adjusted using the Benjamini-Hochberg method, and adjusted p (q) values below 0.05 were considered significant. Analyses were performed in R (v4.3.3; fastMNN in R v4.4.3, sccomp and miloR in R v4.5.3, BayesPrism in R v4.2.3) using Seurat, batchelor, CellChat, spacexr, SpaGene, BayesPrism, sccomp, miloR, edgeR and fgsea.

## Data Availability

Single-cell RNA-sequencing data sets were downloaded from publicly available databases (Gene Expression Omnibus accession codes: GSE184362, GSE193581, GSE232237, GSE182416, GSE191288; Genome Sequence Archive accession number: HRA000686, contact the corresponding authors of Luo et al. (31) for assistance; CNGB Nucleotide Sequence Archive of China National GeneBank accession number: CNP0004262). TCGA bulk RNA-sequencing and clinical outcome data were downloaded from cBioPortal for Cancer Genomics (https://www.cbioportal.org). The VUMC/UW bulk RNA-sequencing data are a retrospective cohort with restrictions on data sharing, as previously described (14). The spatial transcriptomics data have the same restrictions, and the IRB has requested that we do not publicly share individual-level sequencing data. Aggregate-level data for bulk RNA sequencing and spatial transcriptomics will be shared by lead contact upon request. Individual-level data are only available through collaboration following approval of the lead contact and the VUMC IRB. MD Anderson bulk RNA-sequencing data are uploaded to Gene Expression Omnibus (accession number: GSE310793).

## Code Availability

The source codes, analysis scripts, and computational workflows supporting the cancer immunology analyses presented in this study have been deposited in a Github repository to facilitate transparency, reproducibility, and reuse: https://github.com/theweisslab/TAMs_ThyroidCancer

## Acknowledgements

This research was made possible through the American Association for Cancer Research. We thank the Vanderbilt Translational Pathology Shared Resource for their support in tissue sectioning and staining, the Vanderbilt Digital Histology Shared Resource for their support with slide scanning, the Vanderbilt Technologies for Advanced Genomics core facility for their support with sequencing spatial transcriptomics specimens, and the Vanderbilt Technologies for Advanced Genomics Analysis and Research Design for their support with processing spatial transcriptomics data using Space Ranger (10x Genomics). We thank the Eben Rosenthal lab for allowing us to perform confocal microscopy on their Olympus SLIDEVIEW VS200 slide scanning microscope. We also utilized ChatGPT and Claude Opus 5 for wording and sentence structure with authors reviewing and editing the content as needed.

## Funding Statement

This work is the result of NIH funding, in whole or in part, and is subject to the NIH Public Access Policy. Through acceptance of this federal funding, the NIH has been given a right to make the work publicly available in PubMed Central.

• American Society of Cytopathology (Young Investigator Award to VLW).

• American Thyroid Association (2019-0000000090 to VLW).

• NIH (R35GM122516, R01CA244188, and R01CA272875 to EL).

• NIH (VCORCDP K12CA090625, K08CA240901, and R01CA272875 to VLW).

• NIH National Institute of General Medical Sciences T32GM007347 and T32GM152284 to the Vanderbilt MSTP supported MLT and CC.

• V Foundation for Cancer Research (Scholar Award to VLW).

• Children’s Cancer Research Fund (Research Award to VLW).

• American Cancer Society (133934-CSDG-19-216-01-TBG and RSG-22-084-01-MM) to VLW.

• The Petrick Thyroid Cancer Research Fund to JRW.

• The Johns Hopkins Cancer Convergence Institute to LTK.

• The Sidney Kimmel Cancer Center at Johns Hopkins to LTK.

## Ethics Statement

FFPE patient blocks were used for spatial transcriptomics and multiplex immunofluorescence studies as approved by Vanderbilt University Medical Center Institutional Review Board 241741.

