## Supplemental Figures 1-7 for "Phenotypic assessment and spatial mapping of macrophage populations in thyroid cancer identify an association between MARCO expression and outcome"

**A**

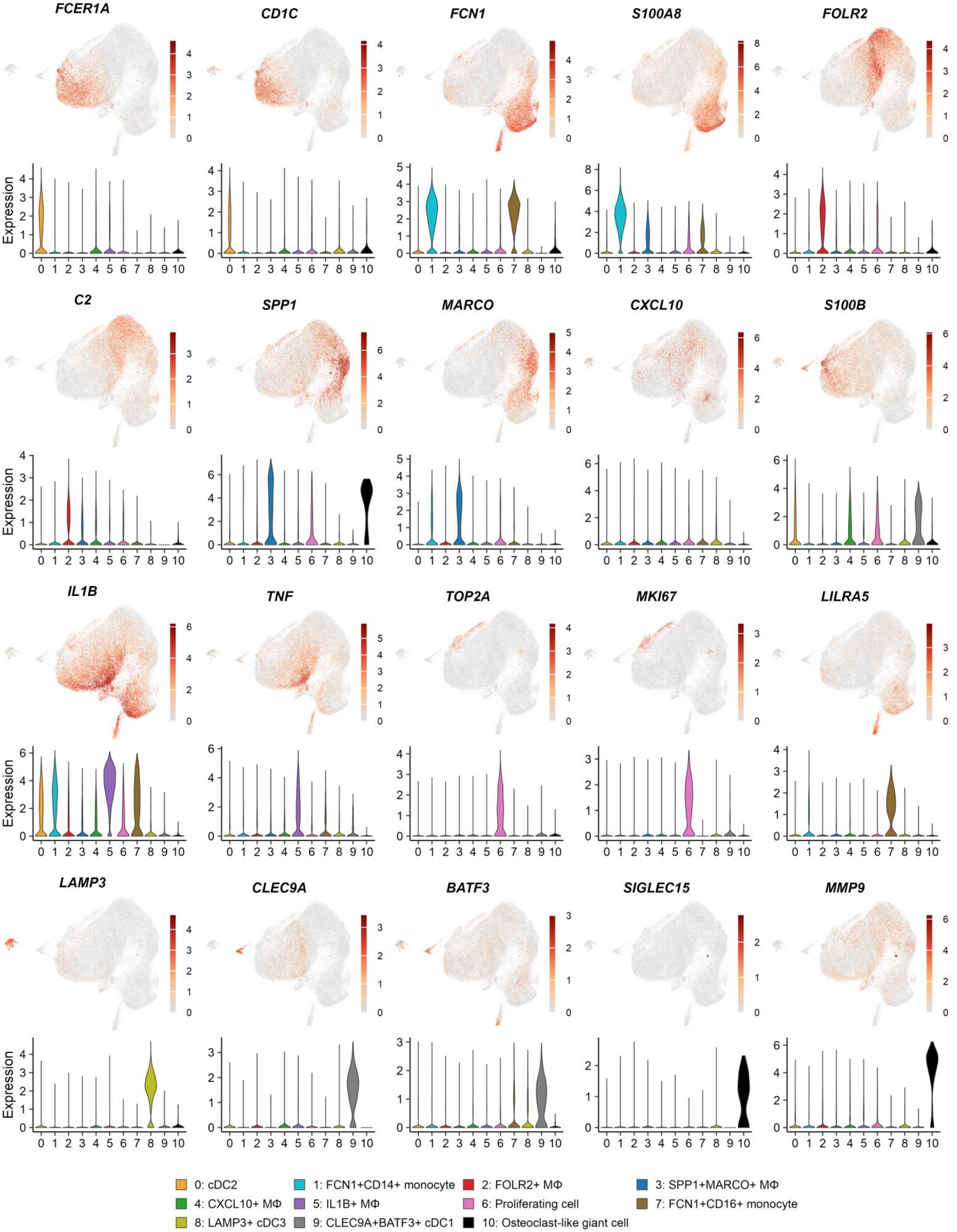


**Supplemental Figure 1: Marker Gene Expression for Each Myeloid Cluster.** a) UMAP and violin plots showing expression of two marker genes per cluster for Clusters 0-6 and 9-10. Clusters 7 and 8 have one marker gene shown.

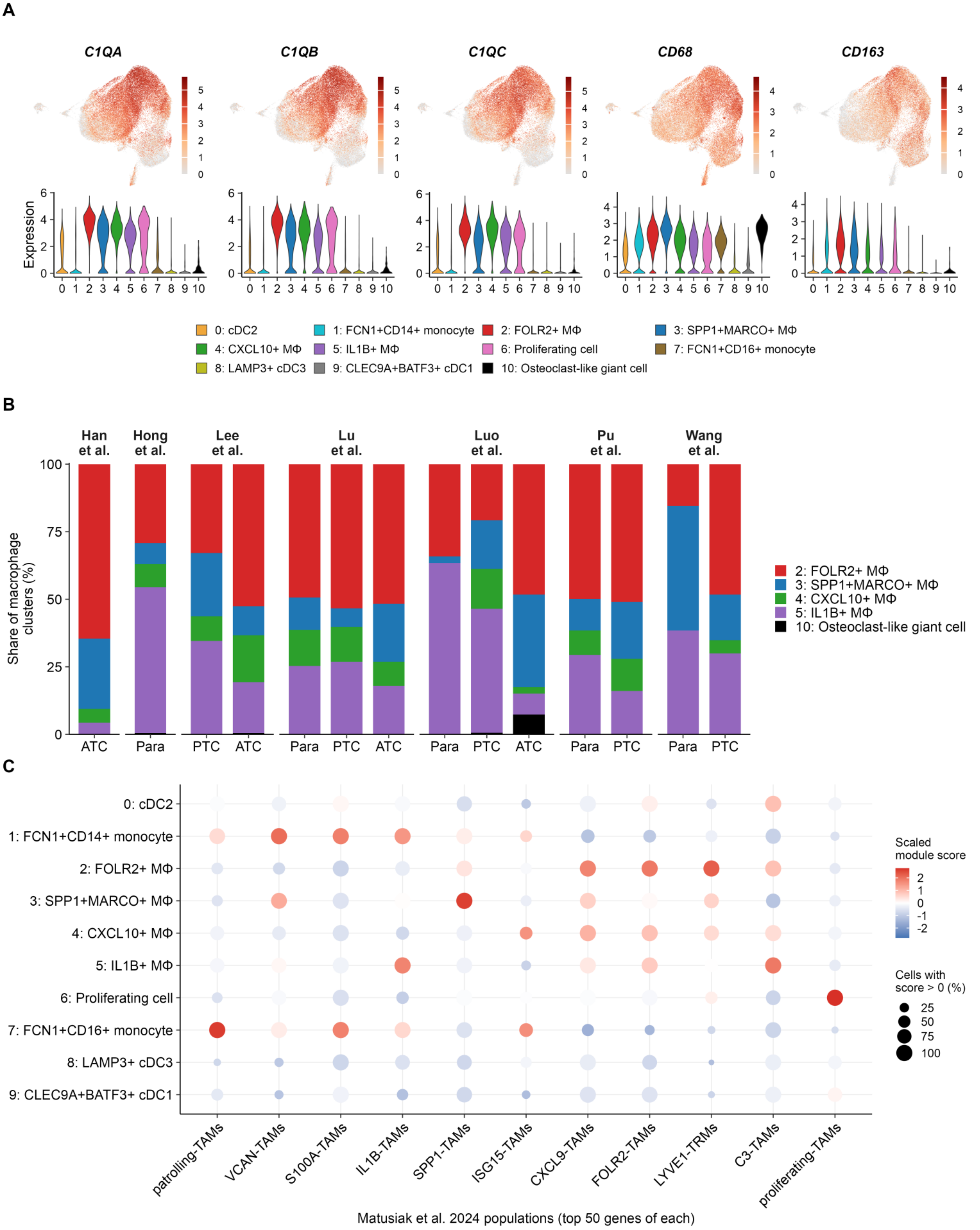



**Supplemental Figure 2: Comparison of Defined Macrophage Clusters to Others.** a) UMAP and violin plots showing expression of general macrophage marker genes across the 11 identified clusters. b) Stacked bar plot showing relative proportion of each macrophage population across histologic subtype and reference paper. c) Scaled dot plot showing each of the clusters defined here against the top 50 genes of the macrophages defined in Matusiak, et al., 2024. Color represents Scaled module score and dot size indicates the percentage of cells with score > 0.

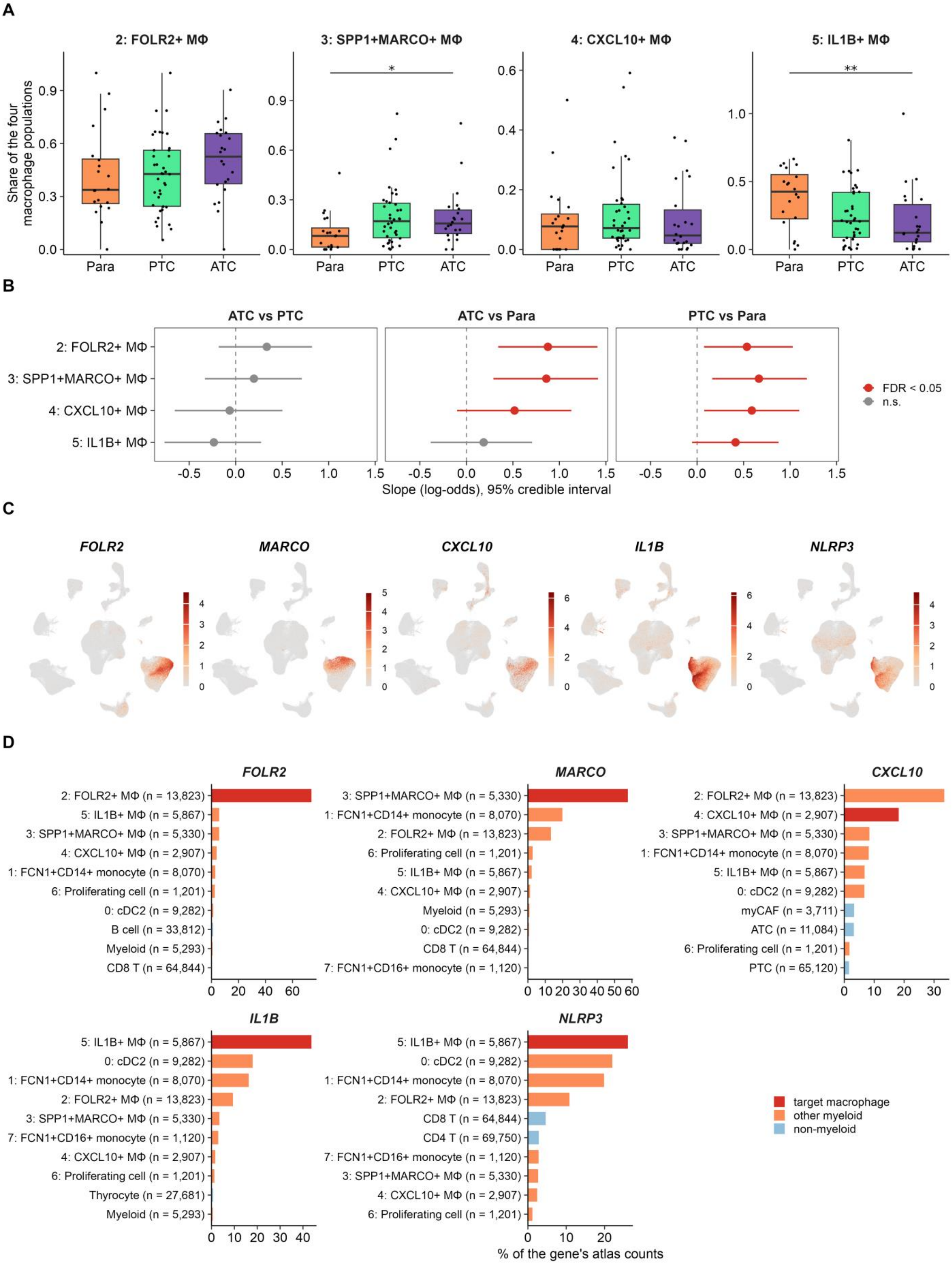


**Supplemental Figure 3: Abundance Differences Between Histologies and Single Gene Expression Shown on UMAP.** a) Box-and-whisker plots of proportion of each macrophage subpopulation compared to all other macrophages in the atlas across distinct histologies (paratumor (orange), PTC (green), ATC (purple)). Each point reflects the proportion in each sample. Statistical significance was identified using sccomp, Posterior FDR **<0.01, *<0.05. b) Forest plot of macrophage populations directly comparing abundance in ATC vs PTC, ATC vs paratumor, and PTC vs paratumor across the scRNA-seq atlas. Red signifies FDR < 0.05. c) UMAP showing single gene expression (*FOLR2, MARCO, CXCL10, IL1B,* or *NLRP3*) across entire scRNA-seq atlas. d) Weighted share of gene expression from the top 10 contributing single cell populations. A population's share is the sum of the gene's expression across all cells in that population, as a percentage of the atlas total.

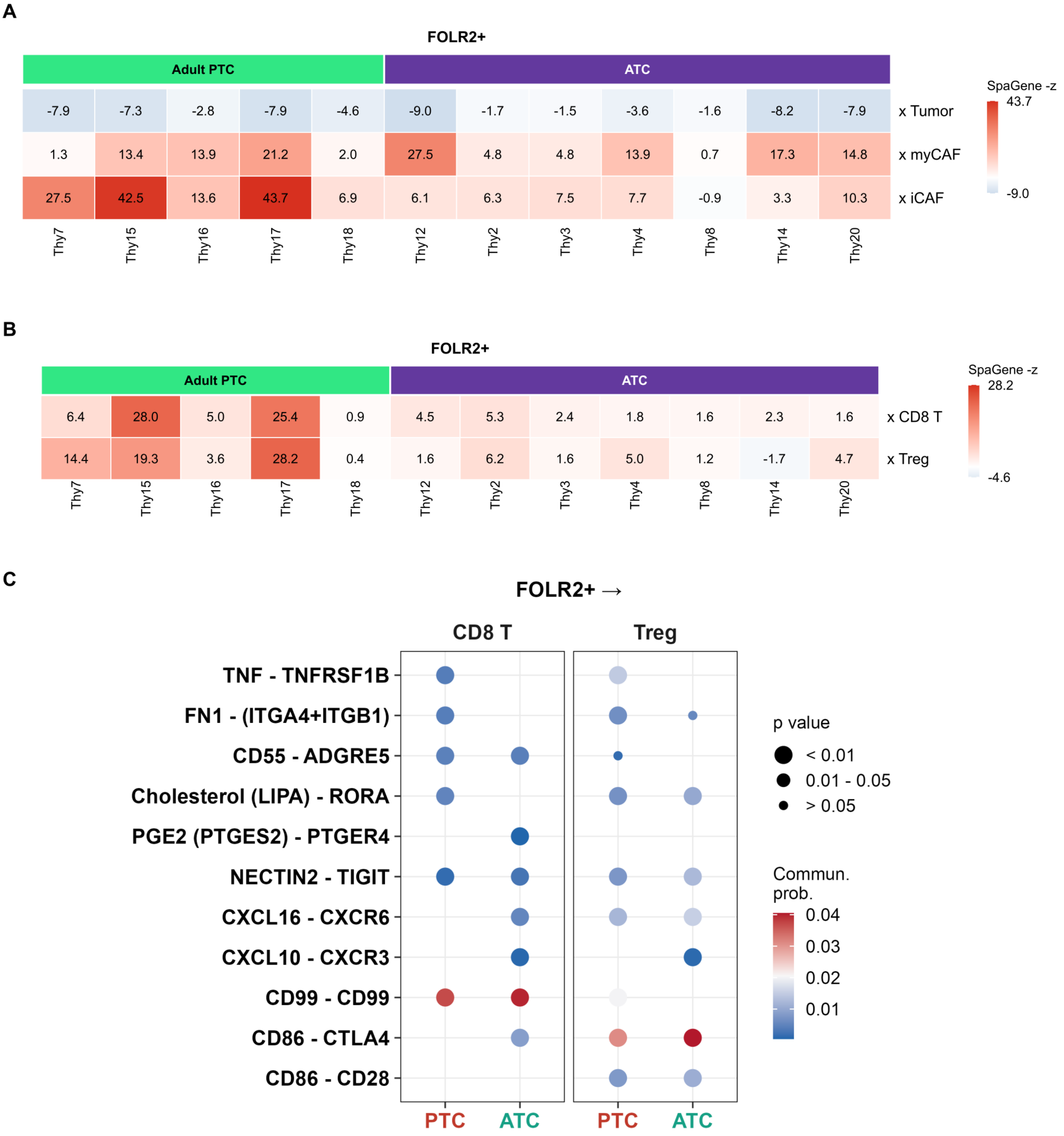


**Supplemental Figure 4: SpaGene co-localization score and ligand-receptor interactions for FOLR2+ macrophages.**
a) SpaGene co-localization analysis of PTC and ATC samples based on the top 5% of spots by RCTD-inferred proportion for each cell type in each section. Co-localization z-scores are shown for FOLR2+ macrophages with tumor cells, myCAFs, and iCAFs. Positive z-scores indicate greater spatial overlap than expected under random distribution. b) SpaGene co-localization analysis of PTC and ATC samples based on the top 5% of spots by RCTD-inferred proportion for each cell type in each section. Co-localization z-scores are shown for FOLR2+ macrophages with CD8 T cells and Tregs. Positive z-scores indicate greater spatial overlap than expected under random distribution. c) Dot plots of selected ligand-receptor interactions showing signals in PTC and ATC samples for FOLR2+ macrophage interactions with CD8 T cells, and Tregs. Dot size represents the permutation P value within each histology. Color represents communication probability.

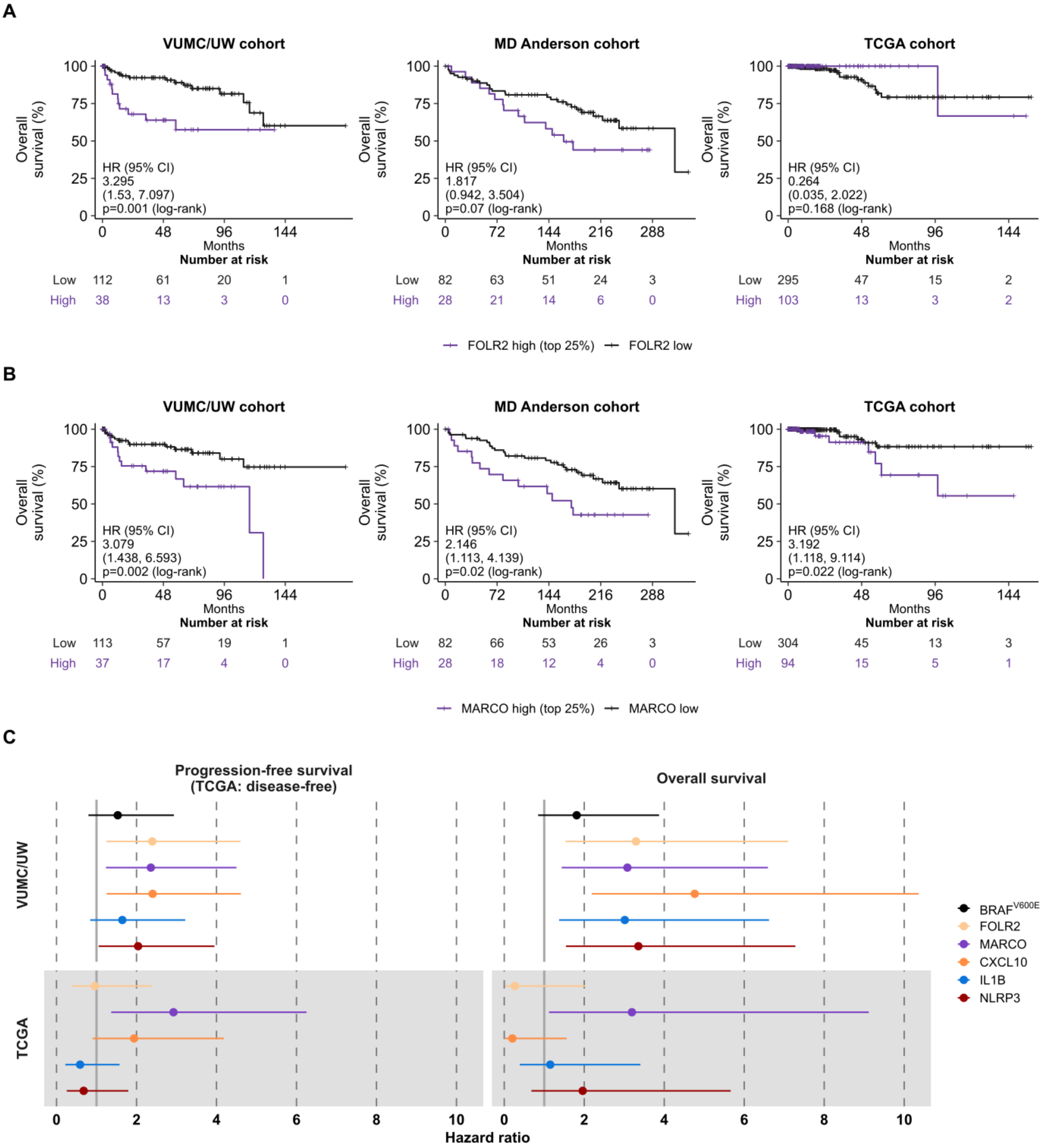


**Supplemental Figure 5: Overall Survival Analysis on Three Bulk Cohorts and Forest Plots on VUMC/UW and TCGA cohorts.** a) Overall survival of VUMC/UW (left), MD Anderson (center), and TCGA (right) cohort survival curves showing each cohort split into FOLR2-high/low by 75th percentile. b) Overall survival of VUMC/UW (left), MD Anderson (center), and TCGA (right) cohort survival curves showing each cohort split into MARCO-high/low by 75th percentile. c) Forest plots depicting hazard ratios of progression-free survival and overall survival of BRAF-V600E mutation and each gene (F*OLR2, MARCO, CXCL10, IL1B,* and *NLRP3*) of each cohort with VUMC/UW cohort (top) and TCGA cohort (bottom).

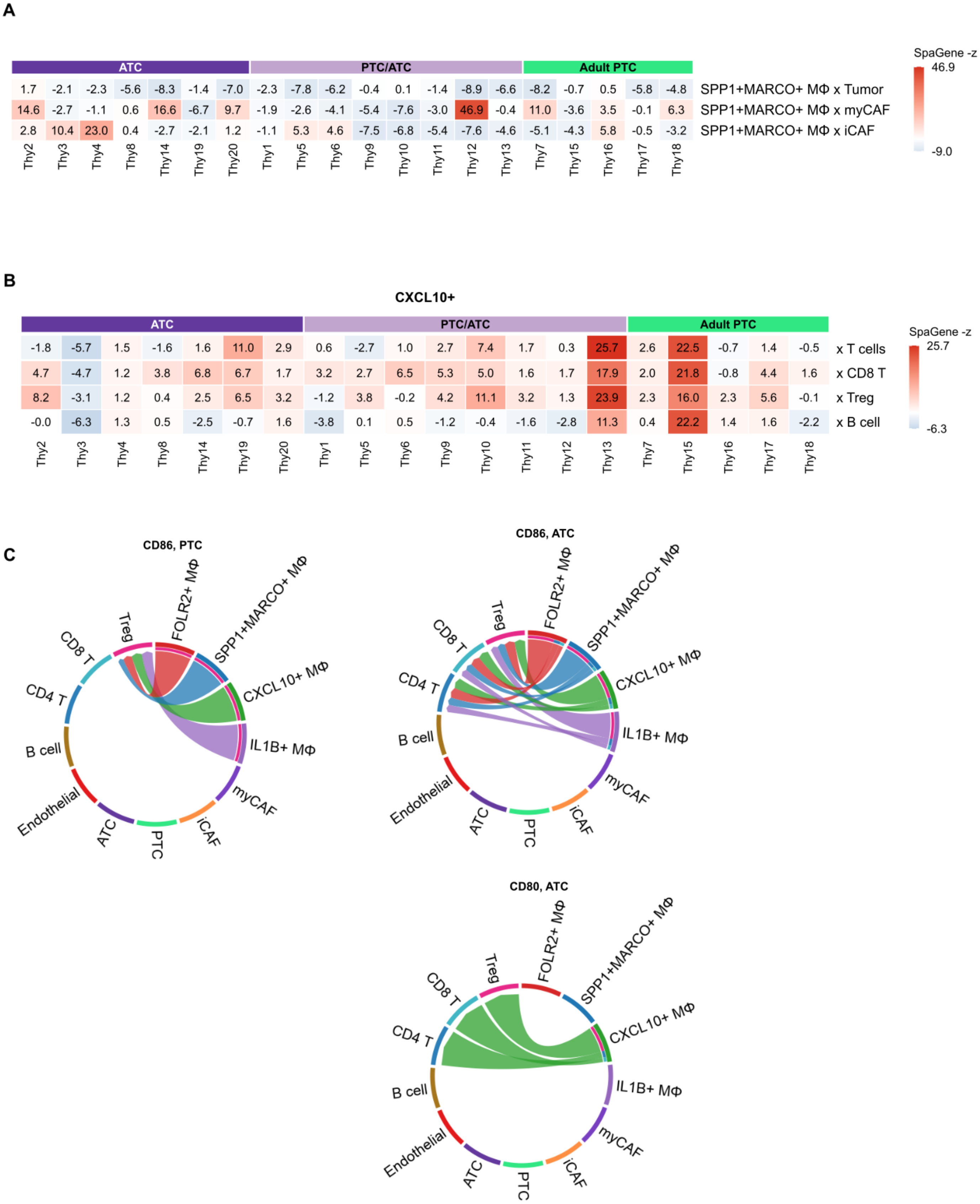



| ATC | | | | | | | PTC/ATC | | | | | | | | Adult PTC | | | | | |
|---|---|---|---|---|---|---|---|---|---|---|---|---|---|---|---|---|---|---|---|---|
| 1.7 | -2.1 | -2.3 | -5.6 | -8.3 | -1.4 | -7.0 | -2.3 | -7.8 | -6.2 | -0.4 | 0.1 | -1.4 | -8.9 | -6.6 | -8.2 | -0.7 | 0.5 | -5.8 | -4.8 | SPP1+MARCO+ MΦ x Tumor |
| 14.6 | -2.7 | -1.1 | 0.6 | 16.6 | -6.7 | 9.7 | -1.9 | -2.6 | -4.1 | -5.4 | -7.6 | -3.0 | 46.9 | -0.4 | 11.0 | -3.6 | 3.5 | -0.1 | 6.3 | SPP1+MARCO+ MΦ x myCAF |
| 2.8 | 10.4 | 23.0 | 0.4 | -2.7 | -2.1 | 1.2 | -1.1 | 5.3 | 4.6 | -7.5 | -6.8 | -5.4 | -7.6 | -4.6 | -5.1 | -4.3 | 5.8 | -0.5 | -3.2 | SPP1+MARCO+ MΦ x iCAF |
| Thy2 | Thy3 | Thy4 | Thy8 | Thy14 | Thy19 | Thy20 | Thy1 | Thy5 | Thy6 | Thy9 | Thy10 | Thy11 | Thy12 | Thy13 | Thy7 | Thy15 | Thy16 | Thy17 | Thy18 | |

| ATC | | | | | | | PTC/ATC | | | | | | | | Adult PTC | | | | | |
|---|---|---|---|---|---|---|---|---|---|---|---|---|---|---|---|---|---|---|---|---|
| -1.8 | -5.7 | 1.5 | -1.6 | 1.6 | 11.0 | 2.9 | 0.6 | -2.7 | 1.0 | 2.7 | 7.4 | 1.7 | 0.3 | 25.7 | 2.6 | 22.5 | -0.7 | 1.4 | -0.5 | x T cells |
| 4.7 | -4.7 | 1.2 | 3.8 | 6.8 | 6.7 | 1.7 | 3.2 | 2.7 | 6.5 | 5.3 | 5.0 | 1.6 | 1.7 | 17.9 | 2.0 | 21.8 | -0.8 | 4.4 | 1.6 | x CD8 T |
| 8.2 | -3.1 | 1.2 | 0.4 | 2.5 | 6.5 | 3.2 | -1.2 | 3.8 | -0.2 | 4.2 | 11.1 | 3.2 | 1.3 | 23.9 | 2.3 | 16.0 | 2.3 | 5.6 | -0.1 | x Treg |
| -0.0 | -6.3 | 1.3 | 0.5 | -2.5 | -0.7 | 1.6 | -3.8 | 0.1 | 0.5 | -1.2 | -0.4 | -1.6 | -2.8 | 11.3 | 0.4 | 22.2 | 1.4 | 1.6 | -2.2 | x B cell |
| Thy2 | Thy3 | Thy4 | Thy8 | Thy14 | Thy19 | Thy20 | Thy1 | Thy5 | Thy6 | Thy9 | Thy10 | Thy11 | Thy12 | Thy13 | Thy7 | Thy15 | Thy16 | Thy17 | Thy18 | |

**Supplemental Figure 6: SpaGene Co-localization of SPP1+MARCO+ Macrophages and CXCL10+ Macrophages and CD80/86 Pathway Networks.** a) SpaGene co-localization analysis of PTC, PTC/ATC, and ATC samples based on the top 5% of spots by RCTD-inferred proportion for each cell type in each section. Co-localization z-scores are shown for SPP1+MARCO+ macrophages with tumor cells, myCAFs, and iCAFs. Positive z-scores indicate greater spatial overlap than expected under random distribution. b) SpaGene co-localization analysis of PTC, PTC/ATC, and ATC samples based on the top 5% of spots by RCTD-inferred proportion for each cell type in each section. Co-localization z-scores are shown for CXCL10+ macrophages with T cells, CD8 T cells, Tregs, and B cells. Positive z-scores indicate greater spatial overlap than expected under random distribution. c) Signaling pathway network diagram showing CD86 signaling in PTC and ATC as well as CD80 signaling in ATC scRNA-seq samples. Pathway diagrams demonstrate the cell(s) from which the signal originates and all cells which express receptors to this ligand. CD80 pathway was not significant in PTC and thus was not shown.

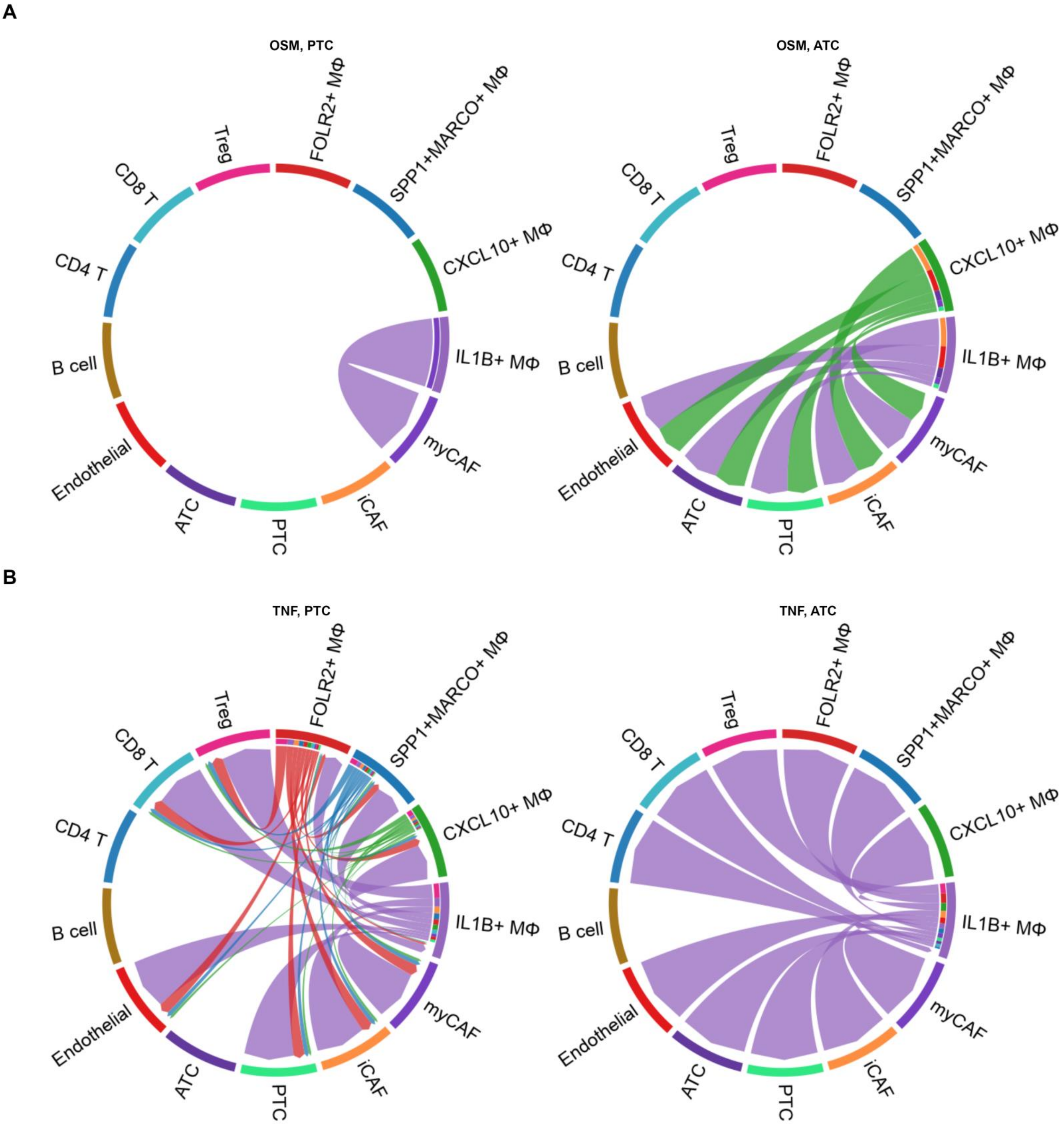



**Supplemental Figure 7: Network Diagrams of Selected Pathways for IL1B+ Macrophages. a**) Signaling pathway network diagram showing OSM signaling in PTC and ATC scRNA-seq samples. Pathway diagrams demonstrate the cell(s) from which the signal originates and all cells which express receptors to this ligand. b) Signaling pathway network diagram showing TNF signaling in PTC and ATC scRNA-seq samples. Pathway diagrams demonstrate the cell(s) from which the signal originates and all cells which express receptors to this ligand.
